# Fine-mapping genetic effects across the phenotype distribution

**DOI:** 10.64898/2026.12.01.770487

**Authors:** Daoyuan Lai, Iuliana Ionita-Laza

## Abstract

Genetic effects on complex traits can vary across the phenotype distribution, yet most existing fine-mapping methods target average genetic effects. We present mqSuSiE, a Bayesian method that jointly fine-maps variants across phenotype quantiles using quantile regression summary statistics. mqSuSiE places a smoothness prior on genetic effect trajectories and accounts for dependence among quantile-specific statistics through an analytically derived covariance structure determined by the quantile grid. It reports posterior inclusion probabilities, credible sets and effect profiles that characterize variation in genetic effects across the distribution while quantifying uncertainty. In simulations, mqSuSiE was well calibrated and more powerful than mean-based SuSiE and multivariate fine-mapping method mvSuSiE, with the largest gains when effects were stronger in the tails and phenotype distributions were skewed.

Across 42 UK Biobank traits spanning blood biochemistry, blood cell traits and physical measures, 12% of significant mqSuSiE credible sets were tail enriched. This proportion varied markedly across traits, from near zero to approximately 40%, with high proportions for several lipid and glycaemic traits and substantially lower proportions for height-related measures. These results reveal trait-specific amplification of genetic effects toward phenotypic extremes that cannot be discerned from average effects alone. In the pooled analysis, tail enrichment was significantly more frequent among credible sets with low-frequency than common top SNPs (odds ratio 1.2; two-sided Fisher exact test *p* = 9.4 × 10^−4^). Pronounced tail amplification involved low-frequency signals at loci with established roles in the corresponding traits, including *TUBB1* and *TPM4* in platelet biology, *SHBG* in circulating sex hormone-binding globulin concentrations, and *S1PR1* in lymphocyte trafficking. These findings connect individual fine-mapped signals to their effects across the phenotype distribution, providing targets for functional investigation.

## 1 Introduction

Recent evidence suggests that the genetic architecture of complex traits can vary across the phenotypic distribution, with some causal variants exerting stronger effects in the tails than in the middle of the distribution, and potentially different variants contributing to central versus extreme trait values (Souaiaia et al., 2026). Standard genome-wide association studies (GWAS) and fine-mapping methods identify variants affecting the conditional mean E(*Y* | *g*) of the phenotype *Y* given genotype *g* (Wang et al., 2020; Zou et al., 2022). However, genetic effects may be heterogeneous across the phenotype distribution, that is, across the conditional quantile function *q*_*Y*_ (*τ*), *τ* ∈ (0, 1) (Wang et al., 2024, 2025). For example, variants may act mainly in the tails of the phenotype distribution, with larger effects in high-risk subgroups than overall (Wang et al., 2025), or may affect phenotypic variability rather than the mean (Yang et al., 2012). Mean-based analyses average over this heterogeneity and may miss quantile-specific genetic effects (Wang et al., 2024).

Our goal here is to perform fine-mapping at a locus with *p* variants while accounting for possible heterogeneity across different quantiles of the phenotype distribution. Quantile regression (QR) (Koenker and Bassett Jr, 1978) provides association statistics across the phenotype distribution in the form of quantile rank-score *z*-scores (Gutenbrunner et al., 1993; Wang et al., 2024, 2025)

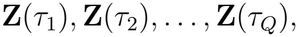

with **Z**(*τ*) being a vector of length *p*. These statistics are correlated because they are computed from the same individuals. In particular, the cross-quantile covariance

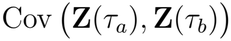

is governed by the quantile regression process and the covariance of a Brownian bridge *B*(*τ*):

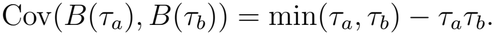

A naïve approach to fine-mapping genetic effects across the phenotypic distribution is to apply standard fine-mapping independently to association statistics estimated at each quantile level (Wang et al., 2026). Although simple, this strategy treats the quantile-specific analyses as unrelated, despite their being derived from the same individuals and therefore strongly correlated. It cannot borrow information across quantiles, may have limited power to detect variants with modest but consistent effects, and can produce unstable or apparently discordant credible sets because of sampling variation and linkage disequilibrium (LD). Furthermore, comparing posterior inclusion probabilities across many quantiles also provides no principled means of distinguishing variants with broadly shared effects from those acting specifically in the center or tails of the distribution. We will therefore develop a joint quantile fine-mapping framework that explicitly models the dependence among quantile-specific association statistics.

A straightforward way to perform fine-mapping at multiple quantiles is via multivariate methods for fine-mapping such as mvSuSiE (Zou et al., 2026). However, unlike multiple traits, quantile-specific association statistics form an ordered and correlated collection,

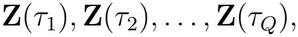

with quantiles being ordered along the same phenotype distribution. Furthermore, the vectors ***β***(*τ*_*q*_) of genetic effects on the conditional quantile at level *τ* _*q*_ are expected to vary smoothly across quantiles. Therefore simply treating the different quantiles as multiple phenotypes and then proceeding with a multivariate fine-mapping method such as mvSuSiE is not optimal: its prior does not use the ordering of the levels, and its residual covariance across phenotypes is estimated, whereas here the cross-quantile covariance is fixed by the quantile grid.

The UK Biobank (UKBB), with dense genome-wide genotype data and standardized measurements of numerous clinically relevant quantitative traits in nearly 500,000 participants, provides a rich resource for investigating how genetic effects vary across the phenotypic distribution. In our previous work (Wang et al., 2024), we performed quantile regression GWAS for 39 anthropometric, biochemical and haematological traits in up to 325,825 unrelated UKBB participants and identified significant heterogeneity of genetic effects across the phenotype distribution, including differences between the tails and the center. These findings establish that genetic associations can vary substantially across the phenotype distribution, but they leave unresolved which variants within associated loci are likely causal. Here we develop a quantile-aware fine-mapping method that distinguishes causal variants shared across the distribution from those acting preferentially in its lower or upper tails (Fig. 1).

**Figure 1:**
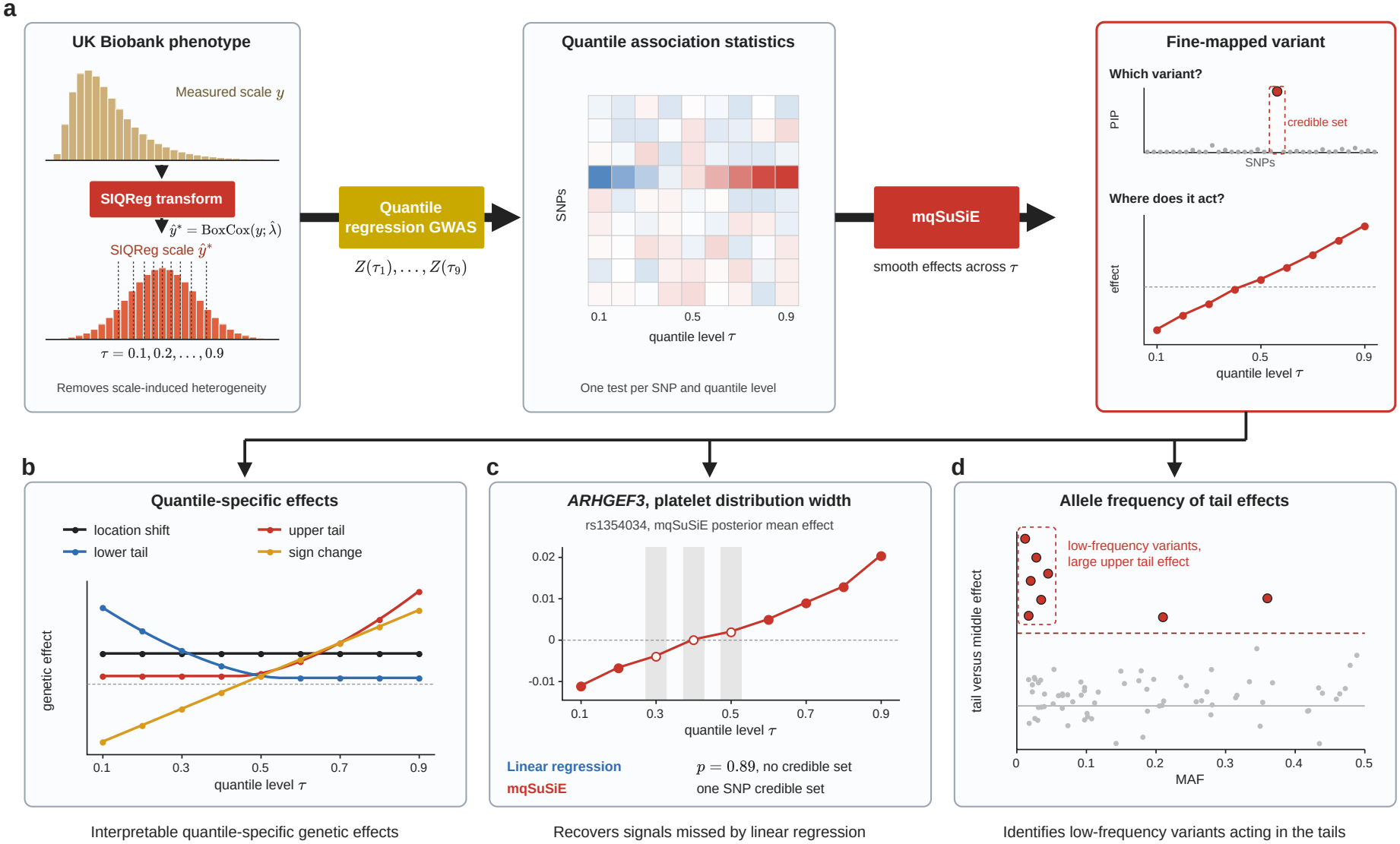
Overview of mqSuSiE. **(a)** The phenotype is transformed to the SIQReg scale, and quantile regression GWAS gives association statistics at nine quantile levels. mqSuSiE fine-maps these statistics jointly across quantile levels. It reports the causal variant, as a posterior inclusion probability (PIP) and a credible set, and how the variant’s effect changes across the phenotype distribution. **(b)** mqSuSiE distinguishes variants that shift the whole distribution from variants acting mainly in a tail or changing sign. **(c)** At *ARHGEF3*, the effect of rs1354034 on platelet distribution width changes sign across the distribution, so linear regression misses it. mqSuSiE resolves it to a single-SNP credible set. Hollow points and grey stripes mark quantile levels where the sign is not confident. **(d)** mqSuSiE identifies low-frequency variants with large tail effects.

Before presenting the details of the proposed fine-mapping method, mqSuSiE, we show as motivation fine-mapping results at the *ARHGEF3* locus, previously identified by QR (Wang et al., 2024) for the trait platelet distribution width. At this locus, rs1354034 was associated with platelet distribution width, with an effect that reversed sign across quantiles: negative in the lower tail and positive in the upper tail, with these opposing effects largely canceling to yield a near-zero effect on the mean. As a result, linear regression misses it entirely (*p* = 0.89). The variant also has functional support: it disrupts a conserved GATA motif within a regulatory element implicated in *ARHGEF3* transcription and is associated with *ARHGEF3* expression in platelets (Wang et al., 2024). Fine-mapping this locus shows why respecting the quantile structure matters (Fig. 2). SuSiE applied to the mean misses rs1354034, consistent with its near-zero mean effect. mvSuSiE, which models quantiles as multiple traits, captures the variant but also reports two additional credible sets containing six and two SNPs, respectively. In contrast, mqSuSiE identifies a single credible set containing only rs1354034. The estimated posterior effect increases steadily across quantiles, from negative in the lower tail to positive in the upper tail, with little evidence of a nonzero effect at the middle quantiles, consistent with the pattern reported by Wang et al. (2024).

**Figure 2:**
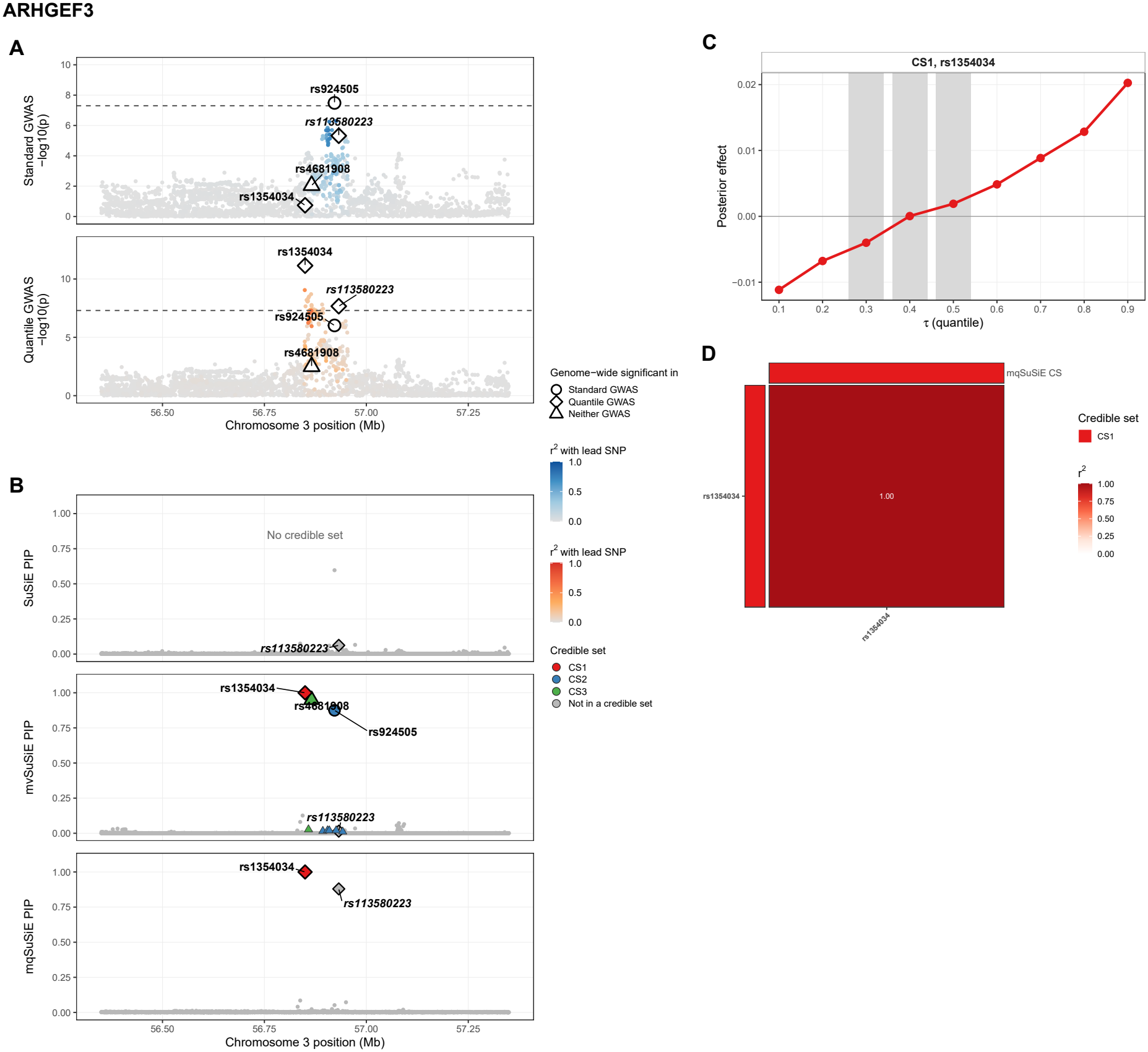
mqSuSiE resolves a quantile specific signal at *ARHGEF3* for platelet distribution width. **(a)** Regional association from LR GWAS (top) and QR GWAS, combining QRS *p* values at *τ* = 0.1, …, 0.9 by ACAT (bottom). The diamond and the triangle mark the quantile lead (rs1354034) and the linear lead (rs924505). Coloured points are members of a credible set (M, mqSuSiE; V, mvSuSiE; top SNP of each set with a black edge). Dashed line, *p* = 5 × 10^−8^. **(b)** PIPs from SuSiE (top), and from mvSuSiE (middle) and mqSuSiE (bottom). Colours mark 95% credible sets, listed by significance with their size, credible set lfsr and the lead they contain. SuSiE finds no credible set; mvSuSiE finds three, with rs1354034 and rs924505 in separate sets; mqSuSiE finds one, the single SNP rs1354034. **(c)** mqSuSiE posterior mean effect of every SNP of each mqSuSiE credible set across *τ*, per s.d. of genotype dosage and per s.d. of the phenotype. Grey stripes, quantiles at which the credible set average lfsr is ≥ 0.01; filled points, SNP minimum lfsr *<* 0.05; hollow points, SNP minimum lfsr ≥ 0.05. **(d)** In-sample LD (*r*^2^, covariates projected out) among the SNPs of the mqSuSiE credible sets.

Analyses of effect heterogeneity depend on the phenotype scale. A variant with an additive effect on a latent scale can exhibit quantile-dependent effects after a nonlinear transformation, and biobank-sized samples provide sufficient power to detect such scale-induced heterogeneity. Standard transformations need not resolve this problem: in simulations with additive latent effects, heterogeneity tests were inflated on inappropriate default and log scales, and particularly after rank-based inverse normal transformation (RINT) (Huang et al., 2026). To address this issue, Huang et al. (2026) proposed scale-independent quantile regression (SIQReg), which selects a Box-Cox transformation by minimizing variation in covariate effects across quantile levels. In UKBB, they reported that SIQReg removed most variance QTL and substantially reduced quantile-dependent signals while retaining biologically plausible examples. We therefore conduct both linear and quantile regression analyses on phenotypes transformed using SIQReg. This choice reduces a major source of scale-induced heterogeneity and provides a more conservative basis for interpreting persistent quantile-dependent genetic effects.

## 2 mqSuSiE: a multi-quantile fine-mapping model

We propose mqSuSiE, a quantile-regression extension of SuSiE for fine-mapping genetic effects that may vary across the phenotype distribution. This section introduces the inferential goal, summary-statistic likelihood, prior, posterior computation, and reported posterior summaries. Detailed derivations are given in the Supplementary Material.

### 2.1 Goal

Let **Y** = (*Y*_1_, …, *Y*_*N*_)^*⊤*^ be the raw phenotype vector, **G** the *N* × *p* genotype matrix at a locus, and **W** the *N × C* covariate matrix, with rows **g**_*i*_ and **w**_*i*_, respectively. We consider the local joint quantile-regression model

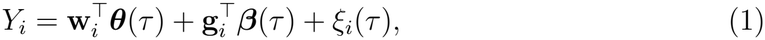

where ***β***(*τ*) = (*β*_1_(*τ*), …, *β*_*p*_(*τ*))^*⊤*^ and the conditional *τ*th quantile of *ξ*_*i*_(*τ*) given (**g**_*i*_, **w**_*i*_) is zero. On a grid *τ*_1_ *<* · · · *< τ*_*Q*_, the parameter of interest is

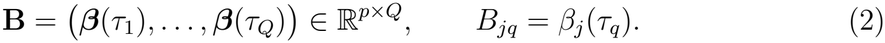

Column *q* of **B** contains the effects of all variants at *τ*_*q*_, whereas row **B**_*j*·_ is the quantile-effect trajectory of variant *j*. Fine-mapping is therefore variable selection on the rows of **B**, allowing effects to vary across quantiles.

Following mvSuSiE (Zou et al., 2026), we distinguish two questions:

1. *Cross-quantile selection*: which variants have a nonzero effect at one or more quantile levels, that is, **B**_*j*·_ ≠ **0**?
2. *Quantile-specific effects*: for a selected variant or signal, at which levels *τ*_*q*_ is its effect sign-confident, and with which sign?

We address (i) using posterior inclusion probabilities and credible sets, and (ii) using local false sign rates.

### 2.2 Summary-statistic likelihood

The data enter through a *p* × *Q* matrix **Z** of quantile rank-score (QRS) *z*-statistics, computed at all quantile levels from the same individuals and covariate-only quantile-regression fits. We show in Section S1.1 that

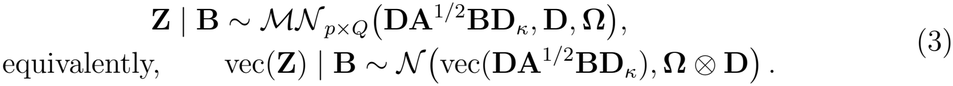

Here vec(·) stacks matrix columns, and

- 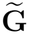 is the genotype matrix obtained by residualising each genotype on **W**, and 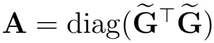 contains the corresponding sums of squares;
- 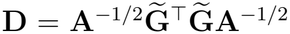 is the in-sample LD matrix of the covariate-adjusted genotypes;
- **D**_*κ*_ = diag{*κ*(*τ*_1_), …, *κ*(*τ*_*Q*_)}, where 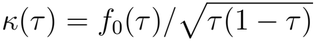 and *f*_0_(*τ*) is the density of the regression error at zero; and
- **Ω** is the Brownian-bridge correlation matrix induced by the quantile grid.

Thus, the covariance between statistics for variants *j, k* and quantiles *τ*_*q*_, *τ*_*r*_ factors into the LD term *D*_*jk*_ and the cross-quantile term Ω_*qr*_. We derive this Kronecker structure rather than assume it (Section S1.2.1); in contrast, mvSuSiE requires an estimated residual covariance across outcomes (Zou et al., 2026). All quantities in (3) are known once *f*_0_(*τ*) has been estimated as described in Section S1.4.

The summary-statistic formulation does not require individual-level data after **Z, A**, and **D** have been constructed. In Section S1.1.1, we show that using in-sample LD yields the quantile analogue of the individual-level/summary-statistic equivalence established for Gaussian regression (Zhu and Stephens, 2017; Zou et al., 2022).

### 2.3 Prior

We place a multivariate sum-of-single-effects prior (Wang et al., 2020) on **B**, conditional on nonnegative component-specific effect-scale hyperparameters 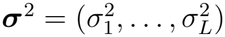:

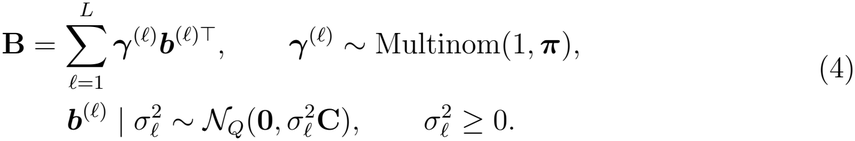

The components are independent a priori over *l* = 1, …, *L*, with the convention that *N*_*Q*_(**0, 0**) is a point mass at **0**. Here *L* is the maximum number of single-effect components, 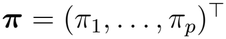 contains the prior variant-assignment probabilities, with 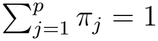 and

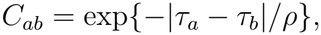

with fixed length scale *ρ >* 0. Component *l* selects one variant through the one-hot indicator vector 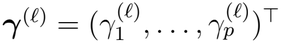, where 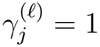 if variant *j* is selected and 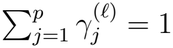, and assigns the selected variant the quantile-specific effect trajectory ***b***^(*l*)^.

Consequently, the prior is sparse across variants, shares the selected variant across quantiles within each component, and allows its effect magnitude and sign to vary smoothly with *τ*_*q*_. The scales 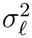 are defined on the phenotype scale and are estimated by empirical Bayes as described next. 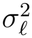 controls the overall magnitude of component *l*’s effect across quantiles. A large 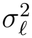 allows a stronger effect; a value near zero indicates little support for that component. For distinct quantile levels, the exponential kernel **C** is positive definite, so the Gaussian prior is proper whenever 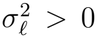 and **C**^−1^ is well defined.

### 2.4 Posterior inference

During iterative Bayesian stepwise selection (IBSS) fitting, the effect scale 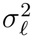 of each single-effect component is estimated by empirical Bayes, by maximizing its marginal likelihood conditional on the current estimates of the other components. The components are updated cyclically until convergence.

Let 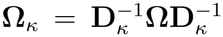 be the covariance across quantile-specific summary statistics after rescaling, and let *s*_*j*_ = *D*_*jj*_*A*_*jj*_. Choose **V** such that

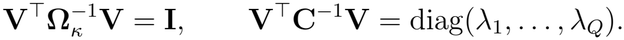

To determine whether component *l* captures a residual signal and to estimate its effect scale, we evaluate its single-effect marginal likelihood. For component *l*, the single-effect log marginal likelihood relative to ***b***^(*l*)^ = **0** is

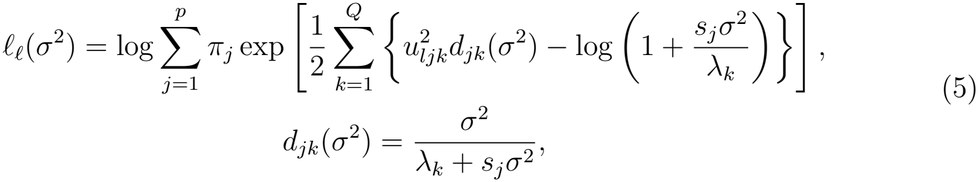

with *l*_*l*_(0) = 0. Here **u**_*lj*_, with *k*th entry *u*_*ljk*_, is

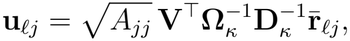

where 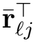 is the *j*th row of the component-specific expected residual matrix

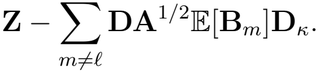

Here **B**_*m*_ = ***γ***^(*m*)^***b***^(*m*)*⊤*^ is the contribution of component *m* to the effect matrix. The empirical Bayes estimate 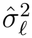 maximizes (5) over *σ*^2^ ≥ 0. If its maximized value does not exceed *l*_*l*_(0) = 0, there is no evidence for an additional signal in the current residual, and we set 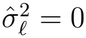 and switch off component *l*. Define the set of active components by

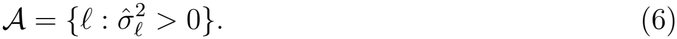

Components with 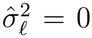 are treated as inactive: their effects are identically zero, and they are excluded from the calculation of variant-level posterior inclusion probabilities and credible sets.

In the second phase, the blocked Gibbs sampler is initialized at the IBSS solution and run with 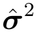 fixed. Combining (3) and (4), its target distribution is

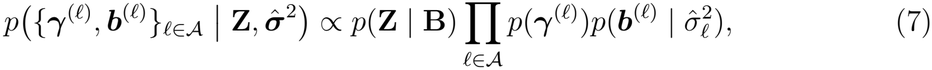

where

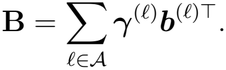

The joint posterior does not factorise across components because the likelihood depends on their sum. Conditional on all active components other than *l*, however, their fitted contributions can be subtracted from **Z** to form a residual matrix **Z**^(*l*)^. Updating component *l* then reduces to a conjugate single-effect problem. Conditional on the fixed estimate 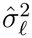, integrating over ***b***^(*l*)^ gives a closed-form Bayes factor 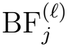 for assigning component *l* to variant *j*, so

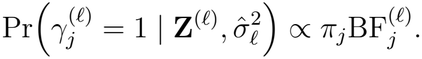

Conditional on the selected variant, ***b***^(*l*)^ has a multivariate Gaussian posterior.

SuSiE combines analogous single-effect updates in a coordinate-ascent algorithm to obtain a variational approximation (Wang et al., 2020). In contrast, mqSuSiE uses IBSS only to estimate the effect scales and obtains posterior summaries from the subsequent blocked Gibbs sampler with these scales fixed.

### 2.5 Posterior summaries

All posterior probabilities below are conditional on the empirical Bayes estimates 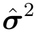, although this conditioning is suppressed from the notation for readability.

For an active component *l* ∈ *A* and variant *j*, define

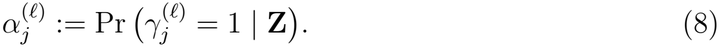

For *l* ∉ *A*, we set 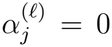 for every *j*. During the update of active component *l* in retained sweep *t*, conditional on the current values of all other components, the sampler records the full conditional assignment probability

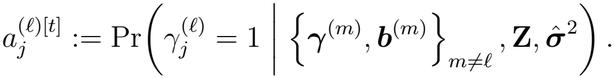

Here, components already updated during sweep *t* enter at their newly sampled values, whereas components not yet updated enter at their values from sweep *t* − 1. We use the Rao-Blackwellised estimator

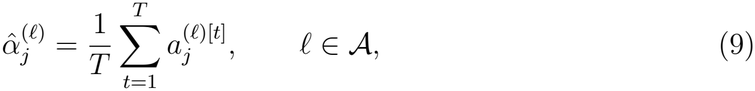

which has no greater Monte Carlo variance than the corresponding average of the sampled indicators (Gelfand and Smith, 1990).

The variant-level PIP is the probability that the effect trajectory of variant *j* is nonzero. Because inactive components are identically zero and active components have continuous effect priors,

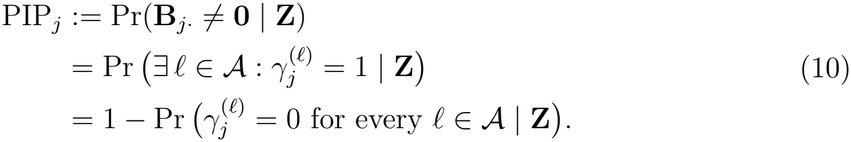

Because the component assignments are generally dependent under the joint posterior, PIP_*j*_ does not generally equal 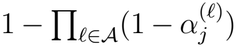. We therefore estimate it directly from the retained joint draws:

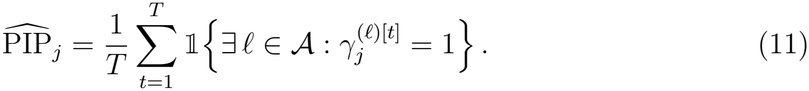

For active component *l* ∈ *A*, the level-*η* credible set *S*^(*l*)^ is the smallest set of variants whose 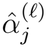 values, sorted in decreasing order, sum to at least *η*; we use *η* = 0.95. As in SuSiE, we retain a credible set only when its purity, i.e. the minimum absolute pairwise LD correlation among its members, exceeds 0.5 (Wang et al., 2020). Purity is computed from **D**.

To identify the quantile levels at which a variant or signal has an effect of confident sign, we use the local false sign rate (lfsr) (Stephens, 2017; Zou et al., 2026). Let 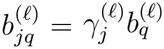 be the effect of variant *j* at quantile *τ*_*q*_ in active component *l*. The conditional lfsr is

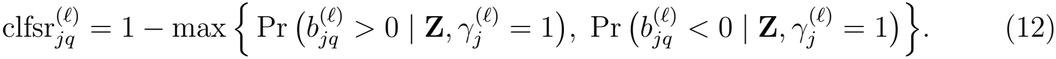

It is the posterior probability that the more likely sign is incorrect, given that variant *j* carries component *l*. Small values indicate high confidence in the sign, whereas values near 0.5 indicate that the sign is essentially uncertain.

#### Variant-level significance

The unconditional lfsr of variant *j* at *τ*_*q*_ in component *l* also accounts for uncertainty in whether *j* is the active variant in that component:

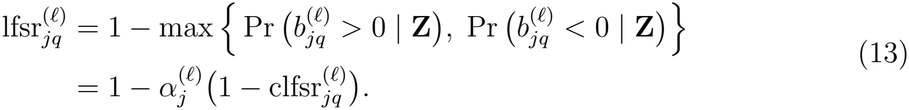

The minimum lfsr over active components is

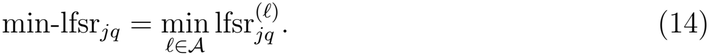

Variant *j* is considered significant at *τ*_*q*_ if it is significant in at least one active component.

#### Credible set significance

A credible set does not by itself indicate the quantiles at which its signal acts. For the credible set associated with active component *l*, we compute the posterior-allocation-weighted average conditional lfsr

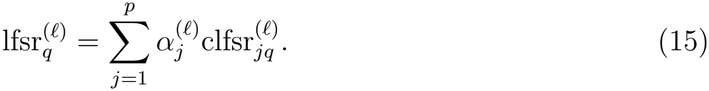

The credible set is declared significant at *τ*_*q*_ when 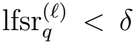 we use *δ* = 0.05. The quantile levels satisfying this criterion define the inferred quantile profile of the signal.

After burn-in, let *t* = 1, …, *T* index retained joint states of the Gibbs sampler. Because ***γ***^(*l*)[*t*]^ and ***b***^(*l*)[*t*]^ belong to the same posterior draw, the conditional distribution in (12) is estimated from draws in which active component *l* is assigned to variant *j*. Let

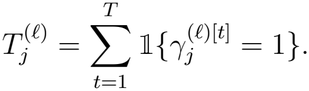

Then

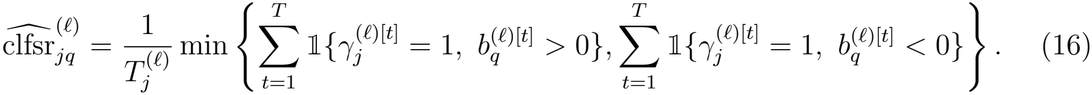

The strict and weak sign inequalities are equivalent because the conditional posterior is continuous. When 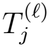 is below a prespecified minimum, the estimate is reported as missing because it has insufficient Monte Carlo support. The remaining lfsr estimates are obtained by substituting 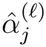 and 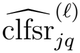 into (13)–(15). For the credible set summary, the sum is restricted to variants with estimable conditional lfsrs and the corresponding 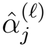 weights are renormalised to sum to one.

### 2.6 Practical details on the different methods considered in the applications

All three methods (mqSuSiE, mvSuSiE and SuSiE) use the same in-sample covariate-adjusted LD matrix **D**, computed as the sample correlation matrix of the residualised genotypes

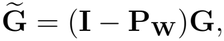

where **P**_**W**_ = **W**(**W**^*⊤*^**W**)^−1^**W**^*⊤*^ is the projection matrix onto the column space of **W**. All three methods also use the same maximum number of single-effect components (*L* = 10), credible set coverage level (0.95), and purity threshold (0.5).

mqSuSiE uses the quantile grid *τ* ∈ {0.1, 0.2, …, 0.9} (*Q* = 9), uniform prior assignment probabilities *π*_*j*_ = 1*/p*, and the exponential prior kernel

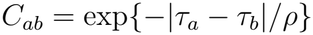

with *ρ* = 0.5. The cross-quantile covariance matrix **Ω** is computed from this grid, and *f*_0_(*τ*) and *κ*(*τ*) are estimated using the procedures described in Sections S1.2.1 and S1.4, respectively.

Within each IBSS sweep, the components are updated sequentially. For each component *l*, its empirical Bayes objective (5), conditional on the current estimates of the other components, is first evaluated on a 60-point logarithmic grid over positive values of *σ*^2^. The maximizer is then refined by golden-section search, and the component posterior is updated using the resulting estimate 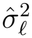. After all components have been updated, the sweep is complete. IBSS sweeps continue until the increase in the evidence lower bound between successive sweeps is less than 10^−3^, or until a maximum of 100 sweeps is reached. Only components in the active set *A* are sampled; switched-off components remain identically zero.

Because the active effect components are exchangeable, their labels may switch across MCMC sweeps without changing the model. We align the labels in post-processing using the method of Stephens (2000): each saved draw is relabelled to best match reference probability profiles constructed from the final 1,000 burn-in sweeps. This deterministic procedure changes only the labels attached to the saved output and does not alter the MCMC transition kernel. Conditional sign probabilities are reported only when the corresponding component selects the variant in at least 20 retained sweeps. A signal is declared sign-confident at quantile *τ*_*q*_ when its lfsr is below 0.05. We do not report duplicate credible sets or sets containing at least *p/*2 variants.

We fit `mvsusie_rss` (Zou et al., 2026), treating the *Q* quantile levels as unordered traits. Its input is the same matrix of QRS *z*-statistics given to mqSuSiE: for each quantile, the rank scores of the phenotype **y**^*\**^ relative to the covariate only quantile regression of **y**^*\**^ on **W** (Section S1.1). We use the canonical covariance mixture of Urbut et al. (2019), comprising *Q* trait-specific components and five shared components, so that *K* = *Q* + 5 = 14. The associated prior scales are estimated by numerically maximizing the empirical-Bayes objective using the R function optim.

The residual correlation matrix is estimated as the sample correlation matrix of the *z*-statistics across variants satisfying max_*q*_ |*z*_*jq*_| *<* 2, as recommended by Zou et al. (2026). If fewer than *Q* + 2 variants satisfy this criterion, the identity matrix is used. The algorithm is run for at most 1,000 iterations. Credible sets are extracted from the fitted object, and a credible set is declared active at quantile *τ*_*q*_ when the component-level lfsr for its corresponding single-effect component is below 0.05.

We implement the SuSiE fit by `susie_rss` (Wang et al., 2020). For each variant, the input is the *t*-statistic from a linear regression of the phenotype on that variant and the covariates, with *N* − *C* − 2 residual degrees of freedom, where *C* is the number of covariates. The residual variance is held fixed, whereas the prior variance of each single-effect component is estimated by empirical Bayes, following the default behavior of susieR. The algorithm is run for at most 100 iterations. Because SuSiE models only the conditional mean, it does not provide quantile-specific effect summaries and is evaluated only for cross-quantile variant selection and credible set recovery.

Table S1 summarizes the common and method-specific settings used in the simulation study.

## 3 Phenotype scale

Whether a genetic effect appears to differ across quantiles depends on the scale on which the phenotype is measured. For example, a variant that increases the log-transformed phenotype by a constant amount has a constant proportional effect on the original phenotype scale. Thus, although its relative effect is the same across the phenotype distribution, its absolute effect increases with the baseline phenotype value, making it appear stronger in the upper tail. To avoid interpreting these scale-dependent differences as genuine heterogeneity in genetic effects, we analyse every trait on a common transformed scale, selected using SIQReg (Huang et al., 2026).

### 3.1 Estimating the phenotype transformation

SIQReg searches the Box-Cox family (Box and Cox, 1964),

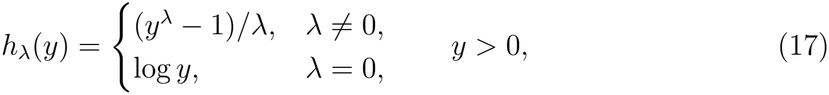

where *λ* = 1 keeps the original scale and *λ* = 0 gives the log scale. Individuals with nonpositive measurements were excluded.

The idea is that, on an appropriate scale, covariates such as age and sex shift the whole phenotype distribution by the same amount, so their quantile regression coefficients are equal at every quantile. SIQReg therefore chooses the *λ* ∈ [−5, 5] that makes the coefficients of a set of target covariates as constant as possible across *τ* ∈ {0.1, …, 0.9}, measuring the departure from constancy by a Wald-type statistic whose covariance is estimated from 500 bootstrap resamples. Following Huang et al. (2026), *λ* was estimated separately in *R* = 25 disjoint subsamples, with quantile regressions fitted by convolution smoothing (He et al., 2023), and the subsample estimates were averaged. We used 13 target covariates (sex, age, squared age and the first ten genetic principal components) and combined their estimates by a DerSimonian-Laird random-effects average (DerSimonian and Laird, 1986). Figure S13 reports 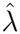 for each trait.

### 3.2 Analysis phenotype

For each trait, we defined the centered, transformed phenotype as

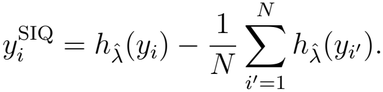

We used this phenotype in both linear and quantile regression GWAS and as the basis for all fine-mapping analyses.

Polygenic background predictions were estimated once per trait using REGENIE step 1 (Mbatchou et al., 2021) with **y**^SIQ^ as the phenotype. For fine-mapping on chromosome *c*, we subtracted the corresponding leave-one-chromosome-out (LOCO) prediction and scaled the result by the standard deviation of the transformed phenotype:

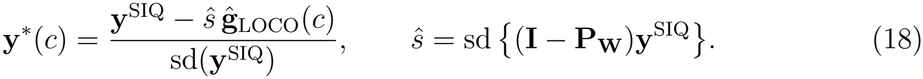

Here, **P**_**W**_ is the projection onto the covariate space. The factor *ŝ* converts the LOCO predictions from the standardised, covariate-residualised phenotype scale to the units of **y**^SIQ^.

For each chromosome, the same **y**^*\**^(*c*) was used to compute the QRS *z*-statistics and the associated nuisance quantities *f*_0_(*τ*) and *κ*(*τ*) (Sections S1.1 and S1.4), as well as the linear regression *t*-statistics supplied to SuSiE for fine-mapping of conditional mean effects. All fine-mapping methods therefore used the same phenotype transformation and polygenic background adjustment.

## 4 Simulation study

### 4.1 Design

Following Wang et al. (2024), we used UKBB genotypes of *n* = 20,000 unrelated White British individuals at one locus (chr8:19,291,998-20,291,997; GRCh37) containing *p* = 4,148 variants. Each genotype was centered and scaled to unit variance, and the genotype matrix **X** was the same in every replication; the covariate, causal variants, effect sizes and phenotype were redrawn in each replication.

Phenotypes followed the heterogeneous effect model of Wang et al. (2025, Eq. 24). Each individual receives a random rank *U*_*i*_ ~ Unif(0, 1), and its phenotype on a latent additive scale is the value of its own conditional quantile function at that rank:

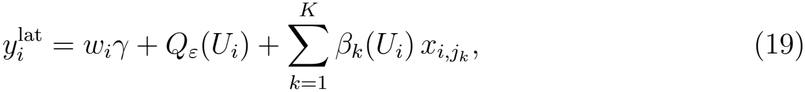

where *j*_1_, …, *j*_*K*_ index the *K* causal variants and *Q*_*ε*_ is the quantile function of a baseline error with mean 0 and standard deviation 1. We considered two baseline errors: a standard normal error, *Q*_*ε*_(*u*) = Φ^−1^(*u*), and a right skewed gamma error with shape 2, standardised to mean 0 and standard deviation 1 (skewness 1.41). Because the same rank *U*_*i*_ drives the baseline error and the genetic effects, genetic effects that vary with *U*_*i*_ also change the conditional spread of the phenotype. The covariate *w*_*i*_ ~ *N* (0, 1) is independent of the genotypes and is centered and scaled to unit sample variance. Its effect has fixed magnitude 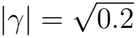 and a random sign, so that it explains a variance of 0.2. Both **w** and the sign of *γ* are drawn from a separate random stream in each replication, so they are identical across the scenarios described below. As in the simulations of Huang et al. (2026), the observed phenotype is not additive: it is the inverse Box-Cox transform (17) of the latent phenotype with *λ*_0_ = 0,

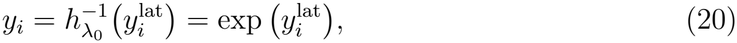

so that effects that are additive on the latent scale are multiplicative on the observed scale, and the observed phenotype is right skewed.

We simulated *K* = 3 causal variants, drawn at random in each replication subject to a pairwise absolute correlation below 0.1. One variant is **global** (global_1), with the same effect *β*_*k*_(*τ*) = *β*_*k*_ at every quantile. The other two are **quantile specific** (qs_1, qs_2), with *β*_*k*_(*τ*) = *β*_*k*_ max{0, 3(*τ* − *τ*_0_)*/*(1 − *τ*_0_)} and *τ*_0_ = 0.7: they have no effect for *τ* ≤ 0.7, and effects *β*_*k*_ and 2*β*_*k*_ at *τ* = 0.8 and 0.9, respectively. The amplitudes *β*_*k*_ are drawn independently from Unif(0.05, 0.08) in each replication, in units of the baseline error standard deviation per standard deviation of the genotype, on the latent scale. The conditional quantile function in (19) must be nondecreasing in *u*. However, quantile-specific genetic effects can violate this condition for individuals with negative standardised genotypes. To ensure monotonicity, we adjust the magnitude of these effects when necessary. Let *S* denote the set of quantile-specific causal variants, and define

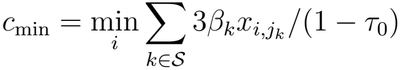

as the most negative combined slope contributed by these variants across individuals. Also, let 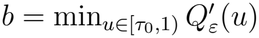 denote the minimum slope of the baseline quantile function over this range. If *c*_min_ ≤ −*b*, the genetic effects may cause the conditional quantile function to decrease. We therefore multiply all quantile-specific amplitudes by the common factor 0.999 *b/*|*c*_min_|, ensuring that the resulting conditional quantile function remains strictly increasing. Finally, we define the true effect matrix used to evaluate all methods as **B** ∈ ℝ^*p*×*Q*^, with *B*_*jq*_ = *β*_*k*_(*τ*_*q*_) if *j* is the *k*th causal variant and *B*_*jq*_ = 0 otherwise. *β*_*k*_(*τ*_*q*_) denotes the effect after the monotonicity adjustment.

Every method analyses the same SIQReg phenotype **y**^SIQ^ (Section 3.2), with 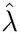 reestimated in each replication from the observed phenotype **y** by the procedure of Section 3.1. Across replications, 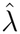 had mean −0.001 (s.d. 0.015) under the normal baseline and −0.006 (s.d. 0.018) under the gamma baseline. Since simulations only include unrelated individuals, no polygenic adjustment is applied.

All three methods use the same covariate adjusted genotypes 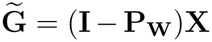, where **W** = (**1, w**), from which the column norms 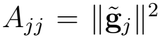 and the in-sample LD matrix **D** are recomputed in every replication. They differ only in how the covariate enters the outcome model. For the two quantile based methods, the covariate is adjusted within the quantile loss: mqSuSiE and mvSuSiE receive the same QRS *z*-statistics, computed from covariate only quantile regressions of **y**^SIQ^ on **W** at each *τ*_*q*_ (Section S1.1), and the phenotype is not residualised. mqSuSiE also receives *κ*(*τ*), with *f*_0_(*τ*) estimated in each replication from the same quantile regression fits by the Hendricks and Koenker difference quotient, with the Powell kernel estimator as a fallback (Section S1.4). For SuSiE, **y**^SIQ^ is residualised on **W**, and the input for each variant is the *t*-statistic from the linear regression of **y**^SIQ^ on that variant and **W**. The remaining settings of each method are given in Section 2.6 and Table S1.

We constructed four scenarios, each replicated *S* = 1,000 times under each baseline error, with at most *L* = 10 single effects for every method.

- **Scenario 1**: the phenotype is influenced by all three causal variants.
- **Scenarios 2-4**: the phenotype is influenced by only one causal variant: global_1, qs_1 or qs_2, respectively.

Each replication uses the same random seeds in all four scenarios, so the scenarios share causal variants, effect amplitudes, ranks and covariates, and differ only in which variants enter the phenotype. The exception is the monotonicity factor, which depends on the quantile specific variants present and can therefore differ between Scenario 1 and Scenarios 3 and 4. Scenarios 2 to 4 are therefore separate experiments, each with less signal, no competing causal variant and a smaller *K*, rather than a decomposition of Scenario 1.

### 4.2 Causal variants and evaluation criteria

Throughout, *s* indexes replications, *j* SNPs and *τ*_*q*_ quantile levels; *C*^(*s*)^ is the collection of credible sets reported by a given method in replication *s*.

Methods are scored against two sets of causal SNPs, based on the true effect matrix **B** for each replication:

- The *set of causal SNPs* with a nonzero effect at one or more quantile levels,

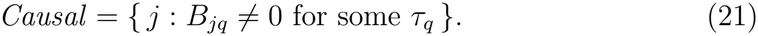

This is the target of the cross quantile question: which SNPs matter anywhere in the distribution.
- The *set of causal SNPs at level τ*_*q*_ whose effect is nonzero at that particular level,

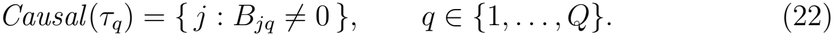

This is the target of the quantile wise question: where along the distribution each SNP acts.

At a given quantile *τ*_*q*_, the two causal sets differ only for SNPs whose effects are zero at that level but nonzero at another quantile. For example, in Scenario 1, *Causal* always contains all three variants, whereas *Causal* (*τ*_*q*_) contains only global_1 for *τ*_*q*_ ≤ 0.7 and all three variants for *τ*_*q*_ ∈ {0.8, 0.9}.

For mqSuSiE, the credible set of effect *l* is the smallest set of SNPs whose 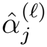 sum to at least 0.95. Credible sets with purity below 0.5 are discarded. For SuSiE and mvSuSiE we use the credible sets returned by each package, with the same coverage and purity thresholds used for mqSuSiE. For mqSuSiE and mvSuSiE, each credible set therefore remains linked to the single effect *l* that produced it, and its lfsr is computed from the posterior of that same effect. SuSiE is fit once to the conditional mean and is evaluated only on the cross quantile question.

Coverage is the proportion of reported credible sets, pooled over replications *s*, that contain at least one cross-quantile causal SNP:

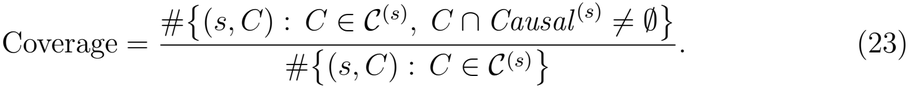

A well calibrated 95% credible set should attain coverage close to 0.95. SuSiE credible sets target a nonzero mean effect, which coincides with membership of *Causal*^(*s*)^ here because every simulated effect curve is nonnegative and not identically zero.

Power is the proportion of cross quantile causal SNPs that lie in at least one reported credible set, computed per replication *s* and averaged:

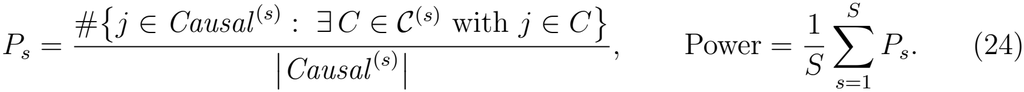

Its denominator is fixed by the design, so it is comparable across methods.

We take the median purity in each replication and average over replications that report at least one credible set. All reported credible sets have purity in [0.5, 1] because sets with purity below 0.5 are discarded.

We also report the average number of credible sets per replication, grouped by size (1, 2, 3-5, 6-10, and *>* 10 SNPs). This helps assess whether gains in power or coverage are accompanied by reporting more credible sets or by reduced resolution through larger sets.

We also count credible sets per replication, regardless of size, and compare this count with the number of causal SNPs *K* (*K* = 3 in Scenario 1 and *K* = 1 in Scenarios 2-4). Sets containing no causal SNP are classified as *false*. Among sets capturing the same causal SNP, one is counted as *distinct true* and the remainder as *redundant true*. These categories distinguish recovery of different causal signals from repeated reporting of the same signal and sum to the total number of reported sets. For example, four sets that capture one causal SNP twice, a second causal SNP once, and no causal SNP in the remaining set yield two distinct true, one redundant true, and one false set. Counts are averaged over all replications, including those reporting no sets, which contribute zeros. Ideally, a method reports *K* distinct true sets and no redundant or false sets.

### 4.3 Results

We compared mqSuSiE, SuSiE and mvSuSiE in their ability to recover variants acting at any quantile using 95% credible sets (Fig. 3). Section S2 presents PIP calibration, power-FDR comparisons, quantile-specific credible sets and running times. mqSuSiE was well calibrated across all scenarios and achieved the highest or near-highest power. Its advantage over mvSuSiE was modest under normally distributed baseline errors but substantial under skewed errors, particularly for variants acting only in the upper tail.

**Figure 3:**
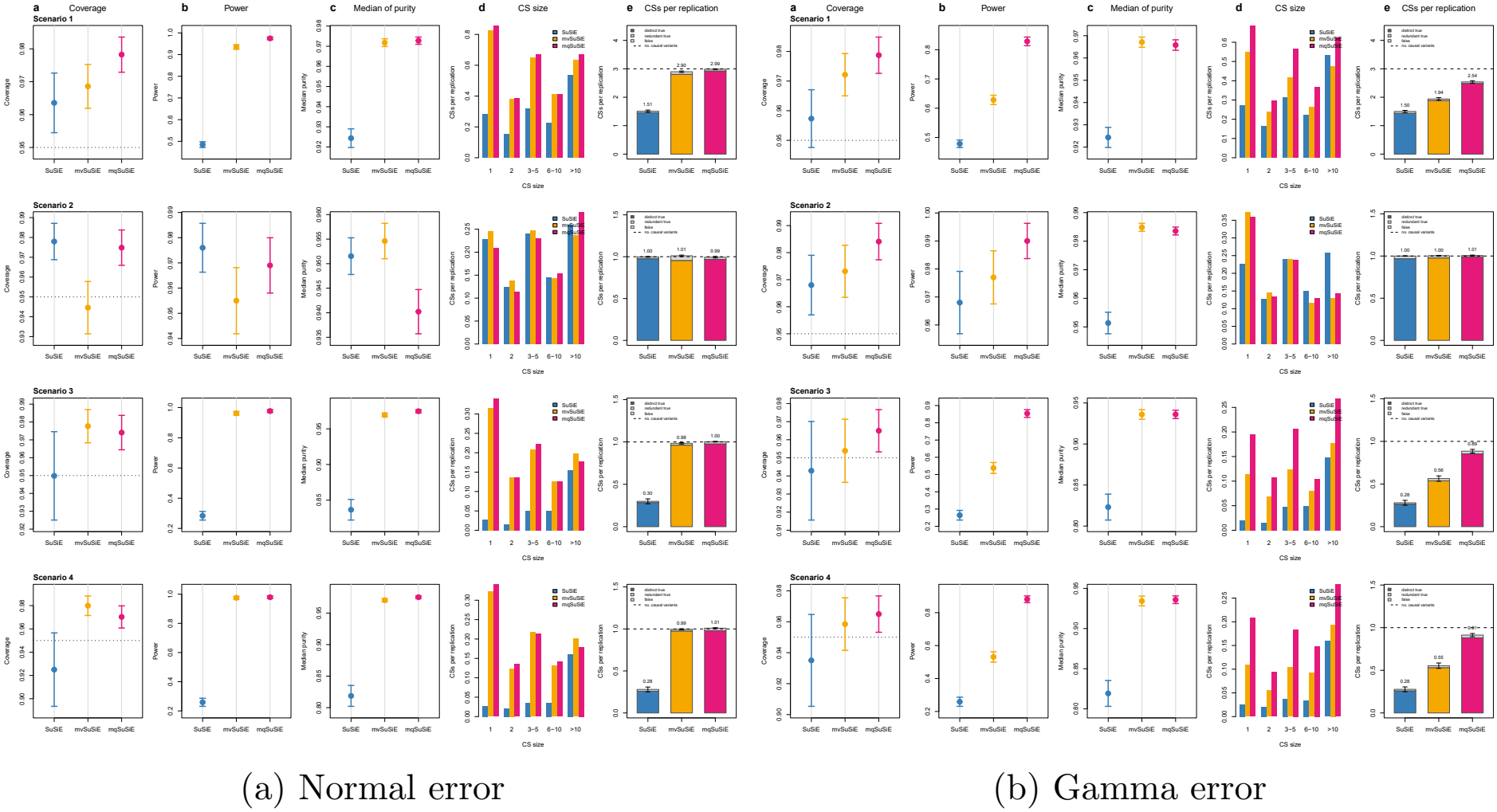
Cross quantile 95% credible sets from SuSiE, mvSuSiE and mqSuSiE in simulated data under normal and gamma baseline errors. **(a)** Normal baseline error. **(b)** Standardized gamma baseline error (shape 2, mean 0, standard deviation 1). In both, the observed phenotype is the inverse Box-Cox transform of the latent phenotype with *λ*_0_ = 0, and every method analyses the SIQReg phenotype. Rows correspond to Scenarios 1 to 4 (*S* = 1,000 simulations per scenario; *L* = 10 for all methods). For SuSiE, CSs are from the LR model. The CSs are evaluated using the following metrics: ‘coverage’, the proportion of CSs containing a cross quantile causal SNP; ‘power’, the proportion of cross quantile causal SNPs included in at least one CS; and ‘median purity’, in which ‘purity’ is defined as the smallest absolute correlation among all SNP pairs in a CS. Histograms show the number of CSs per simulation in each size bin. The last column shows the average number of credible sets per simulation (value above each bar) against the number of causal SNPs (dashed line). Each bar is split into distinct true (method colour; one per captured causal SNP), redundant true (light shade; further CSs capturing an already captured causal SNP) and false (grey; no causal SNP) CSs. The three parts add up to the bar height. Redundant and false CSs are rare, so these two parts appear as thin strips at the top of each bar. Error bars show twice the empirical s.e. of the total number of CSs per simulation.

SIQReg recovered the latent scale under both baseline error distributions, despite large differences in the observed phenotype shapes (Fig. S1). Under the normal baseline, the observed phenotype *y* = exp(*y*^lat^) was right-skewed (skewness 8.39), whereas its SIQReg transformation was nearly symmetric (skewness 0.00). Under the gamma baseline, SIQReg reduced the observed skewness from 100.0 to 1.03, close to that of the latent phenotype (1.08). In both settings, 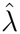 was close to the true *λ*_0_ = 0, so the methods were compared on approximately the latent scale on which the simulated effects **B** were defined. The gamma setting therefore evaluates performance when the phenotype remains skewed even on the correct scale. This skewness produces differences in density across quantiles, affecting the precision with which effects can be estimated in the lower and upper tails.

Under the normal baseline, both quantile methods recovered nearly all causal variants, whereas SuSiE missed most quantile-specific signals (Fig. 3a). In Scenario 1, all methods achieved coverage above 0.95, but power was 98% for mqSuSiE, 94% for mvSuSiE and 49% for SuSiE. The corresponding numbers of credible sets per replication were 2.99, 2.90 and 1.51, compared with three causal variants. Both quantile methods achieved median purity of 0.97, compared with 0.92 for SuSiE. In Scenario 2, which contained only the global-effect variant, mqSuSiE and SuSiE performed similarly, with coverage of 0.978 and 0.975 and power of 0.976 and 0.969, respectively. mvSuSiE had slightly lower coverage (0.945; power 0.955), consistent with its overconfident PIPs (Fig. S3). In Scenarios 3 and 4, each containing a single quantile-specific variant, SuSiE had low power (0.26-0.28), consistent with the weak mean effect. In contrast, mqSuSiE and mvSuSiE recovered the variant in nearly every replication, with power of 0.98 and 0.96-0.98, respectively, coverage above 0.95 and median purity near 0.97. Overall, under normal errors, mqSuSiE achieved a modest power advantage over mvSuSiE while maintaining high coverage and credible set purity. Both quantile methods rarely reported false or redundant sets and substantially outperformed mean-based SuSiE for tail-specific signals.

The differences between methods widened under the gamma baseline (Fig. 3b). In Scenario 1, mqSuSiE achieved power of 83%, compared with 63% for mvSuSiE and 48% for SuSiE. All three maintained coverage above 0.95. mqSuSiE reported 2.54 credible sets per replication, compared with 1.94 for mvSuSiE and 1.50 for SuSiE, with the same median purity as mvSuSiE (0.97). In Scenario 2, all three methods recovered the global-effect variant in nearly every replication (power 0.97-0.99; coverage 0.97-0.98). The largest differences occurred in Scenarios 3 and 4, each containing a single quantile-specific variant. mqSuSiE retained substantially higher power (0.85-0.88) than mvSuSiE (0.53-0.54), whereas SuSiE’s power remained low (0.26). Both quantile methods maintained coverage above 0.95 (0.965 for mqSuSiE and 0.954-0.958 for mvSuSiE) and median purity near 0.94. SuSiE’s coverage was slightly below the nominal level (0.943 and 0.935). Thus, mqSuSiE’s advantage was greatest for tail-specific signals under skewed errors, with gains in power accompanied by high coverage and comparable credible set purity.

One possible explanation for the larger performance gap under gamma errors is the low density in the upper tail, which reduces precision at the quantiles where the tail-specific variants act. mqSuSiE’s structured modeling may help combine this weaker evidence across quantiles. A refitting analysis showed that much of the performance gap arose from the treatment of cross-quantile correlation. Fixing mvSuSiE’s residual correlation at the Brownian bridge correlation **Ω**, with all other settings unchanged, eliminated the differences under normal errors and resolved its undercoverage in Scenario 2 (coverage 0.976; Section S2.5). Under gamma errors, the gap narrowed substantially, although mqSuSiE retained higher power: 0.83 versus 0.81 in Scenario 1 and 0.85-0.88 versus 0.78-0.84 in Scenarios 3 and 4. Thus, using the analytically derived correlation accounted for much of the gain, while the remaining advantage may reflect differences in prior specification and effect scaling, including mqSuSiE’s smoothness prior.

Variant-level and quantile-specific analyses supported the credible set results. mqSuSiE PIPs were approximately calibrated across all scenarios under both baselines, and its power-FDR curves showed modest gains over mvSuSiE under normal errors and substantially larger gains under gamma errors (Figs. S3 and S5). Quantile-specific credible sets showed a similar pattern (Figs. S4 and S6).

## 5 UK Biobank data analyses

A key strength of quantile regression is that it characterizes how genetic effects vary across the phenotype distribution, rather than summarising them by a single average effect. We first present several example loci at which the genetic effects of a variant change across quantile levels of the phenotype. We then show a more comprehensive analysis on the tail effects of fine-mapped variants for a wide range of traits.

### 5.1 Preprocessing

We analysed 385,097 UKBB participants of White British ancestry (field 22006), including related individuals and excluding those with genotype missingness greater than 0.10. For each trait, we used the baseline measurement. The trait-specific analysis sample required a nonmissing phenotype, complete covariate data, and genotypes passing individual-level quality control; it ranged from 290,235 (FEV1 and FVC) to 382,983 (waist circumference) individuals, with a median of 366,264 across the 42 traits. The phenotype is transformed by SIQReg (Huang et al., 2026), as described before. All models included sex, age, genotyping batch, and the first ten genetic principal components. Sex and batch were encoded as indicator variables; age and the principal components entered numerically. Redundant columns were removed to obtain a full-rank covariate matrix **W** containing an intercept.

Polygenic effects were estimated using REGENIE step 1 (Mbatchou et al., 2021) applied to the autosomal array genotypes after quality control in PLINK: minor allele frequency ≥ 0.01, minor allele count ≥ 100, variant missingness ≤ 0.10, Hardy-Weinberg equilibrium *P ≥*10^−15^, and individual missingness ≤ 0.10. Ridge regression of the covariate-adjusted phenotype produced leave-one-chromosome-out (LOCO) predictions **ĝ**_LOCO_(*c*) for chromosome *c*.

Imputed variants were retained if they had minor allele frequency ≥ 0.01, call rate ≥ 0.90, and exact Hardy-Weinberg equilibrium *P* ≥ 10^−4^ in the analysis sample. Variants were also required to pass the GWAS quality-control filters, and missing genotype calls were set to the major-allele homozygote.

Before fine-mapping a locus on chromosome *c*, we removed the corresponding LOCO polygenic prediction:

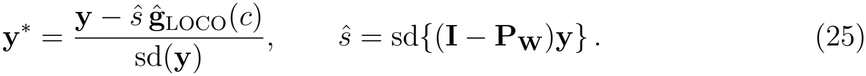

Here, **y** and **ĝ**_LOCO_(*c*) are the SIQReg transformed phenotype and its LOCO prediction for the mean-based analyses, and the raw phenotype and its LOCO prediction for the quantile-based analyses. **ĝ**_LOCO_(*c*) is on the standardized covariate-residual scale, so multiplication by *ŝ* restores the scale of **y**. Division by sd(**y**) expresses genetic effects in units of the standard deviation of **y**.

Fine-mapping loci were defined as the regions within 500 kb of each index variant, excluding the major histocompatibility complex. Within each locus, genotype dosages were first scaled to unit standard deviation and then residualized with respect to **W**:

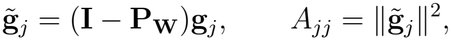

where **g**_*j*_ denotes the scaled dosage vector. Writing 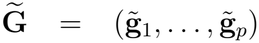 and **A** = diag(*A*_11_, …, *A*_*pp*_), we computed the in-sample LD matrix as

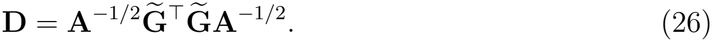

This matrix contains the genotype correlations conditional on **W** and was used by all methods.

For each chromosome *c* and quantile level *τ*_*q*_ ∈ {0.1, …, 0.9}, we fitted a single covariate-only quantile regression of the chromosome-specific LOCO-adjusted raw phenotype *Y* ^*\**^(*c*) on **W**. Suppressing the chromosome index for notational simplicity, the resulting rank-score vector 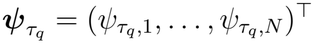 had elements

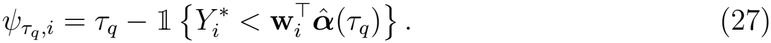

For each variant *j* on that chromosome, we then computed the QRS *z*-statistic

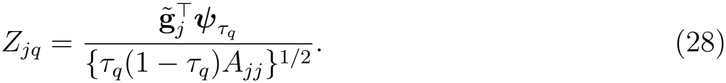

These statistics were used by mqSuSiE, mvSuSiE, and by the separate SuSiE fits at each quantile level.

For mqSuSiE, the quantile-specific scaling factors *κ*(*τ*) = *f*_0_(*τ*)*/*{*τ* (1 − *τ*)}^1*/*2^ were computed for each chromosome from the same covariate-only quantile regression fit, using the nuisance-density estimates described in Section S1.4.

For mean-based SuSiE, we used the genotype *t*-statistics from linear regressions of the LOCO-adjusted phenotype **y**^*\**^ on each genotype **g**_*j*_, adjusting for **W**.

### 5.2 *ARHGEF3* and platelet distribution width

The *ARHGEF3* locus on chromosome 3 illustrates how genetic effects that change sign across phenotype quantiles can be missed by mean-based analyses. The phenotype, platelet distribution width, measures variation in platelet size and has been linked to vascular disease and certain cancers. In a QR GWAS of 316,707 UKBB participants, Wang et al. (2024) identified rs1354034 as the lead variant at this locus. Its effects were negative at lower quantiles (approximately −0.03 at *τ* = 0.1), near zero at the median, and positive at upper quantiles (approximately 0.025 at *τ* = 0.9), with highly significant effects in both tails. These opposing effects cancel in the conditional mean, yielding essentially no association by linear regression (*β* = 0.00034, *p* = 0.89); thus, the locus was detected only by QR. The variant also exhibited a strong interaction with age (*p* = 9.1 × 10^−16^), possibly reflecting increased platelet activation with aging. Functional evidence supports rs1354034 as a regulatory candidate: it lies within an *ARHGEF3* regulatory element, disrupts a conserved GATA motif, and is associated with *ARHGEF3* expression in platelets and, in *trans*, with expression of *VWF* and other platelet and megakaryocyte genes (Wang et al., 2024).

The marginal GWAS associations do not establish which variants at the locus are causal after accounting for LD. This locus also presents a particular challenge: rs1354034 has almost no mean association, leaving little information for mean-based fine-mapping despite its strong quantile-dependent effects. Meanwhile, the mean-based GWAS in our larger sample identifies an association at a nearby variant uncorrelated with rs1354034. The *ARHGEF3* locus therefore provides a test case for three questions: whether the nearby mean association remains supported after fine-mapping, whether mqSuSiE resolves the quantile association to rs1354034 alone or to a small credible set containing it, and whether its posterior effect profile recovers the sign reversal observed in the marginal analysis.

LR and QR GWAS prioritised different variants at the *ARHGEF3* locus (Fig. 2A). LR identified rs924505 (− log_10_ *p* ≈ 7.5), whereas QR, combining evidence across nine quantiles, prioritised rs1354034 (− log_10_ *p* ≈ 11.1), which showed little mean association (− log_10_ *p <* 1). QR also identified rs113580223 (− log_10_ *p* ≈ 7.7). The three variants were essentially uncorrelated (pairwise *r*^2^ ≤ 0.025).

We fine-mapped the 1 Mb window centered on the QR GWAS lead variant rs1354034 (chr3: 56.35 to 57.35 Mb; *n* = 372,237; *p* = 3,453 SNPs), which also contains the LR lead rs924505 and the additional QR-associated variant rs113580223. We compared mqSuSiE with SuSiE applied to the mean-based statistics and mvSuSiE applied to the nine quantile levels treated as separate traits (Fig. 2B).

Both mqSuSiE and mvSuSiE resolved the quantile association to a singleton credible set containing rs1354034, whereas mean-based SuSiE reported no credible set (Fig. 2B). Under mqSuSiE, rs1354034 had PIP close to one and sign-confident effects at six of the nine quantile levels. This was its only 95% credible set at the locus. mvSuSiE reported two additional credible sets. One contained six SNPs, including the LR lead rs924505 (PIP ≈ 0.87), with sign-confident effects at all nine quantiles. SuSiE assigned rs924505 a PIP of approximately 0.60, whereas mqSuSiE assigned it a PIP of approximately 0.05. The other mvSuSiE set contained two highly correlated SNPs with weak marginal evidence of association in both GWAS and met the sign-confidence threshold only at *τ* = 0.9. The additional QR-associated variant rs113580223 received a high PIP from mqSuSiE (≈0.88) but belonged to no reported credible set; its PIP was below 0.07 under both other methods. Thus, both quantile-based methods localized the association to rs1354034 alone, but mqSuSiE reported one credible set compared with three from mvSuSiE. The additional mvSuSiE sets cannot be classified as false positives because the causal architecture at the locus is unknown.

The mqSuSiE posterior effect for rs1354034 increases monotonically from negative in the lower tail to positive in the upper tail, with limited sign confidence near the centre (Fig. 2C). This pattern agrees with Wang et al. (2024), with opposing tail effects consistent with partial cancellation in the mean.

### 5.3 *FTO* and BMI

The *FTO* region is a major BMI locus with effects on both the mean and variance of BMI and stronger effects toward the upper tail (Yang et al., 2012; Williams, 2012; Abadi et al., 2017). Functional studies implicate regulation of *IRX3* and *IRX5* : the risk allele of rs1421085 disrupts an ARID5B repressor motif, increases their expression in adipocyte precursors, and reduces thermogenesis (Claussnitzer et al., 2015). Its variance association persists after SIQReg transformation, supporting this locus as a test case for heterogeneity remaining after phenotype scale adjustment (Huang et al., 2026). Both GWAS detected the locus (Fig. 4A), with LR lead rs1421085 (− log_10_ *p* ≈ 270) and QR lead rs11642015 (− log_10_ *p* ≈ 185) in near-complete LD. The latter was also highlighted by Wang et al. (2024) for its stronger upper-quantile effects. We fine-mapped a 1 Mb window centered on rs11642015 (*n* = 382,402; *p* = 3,180 SNPs).

**Figure 4:**
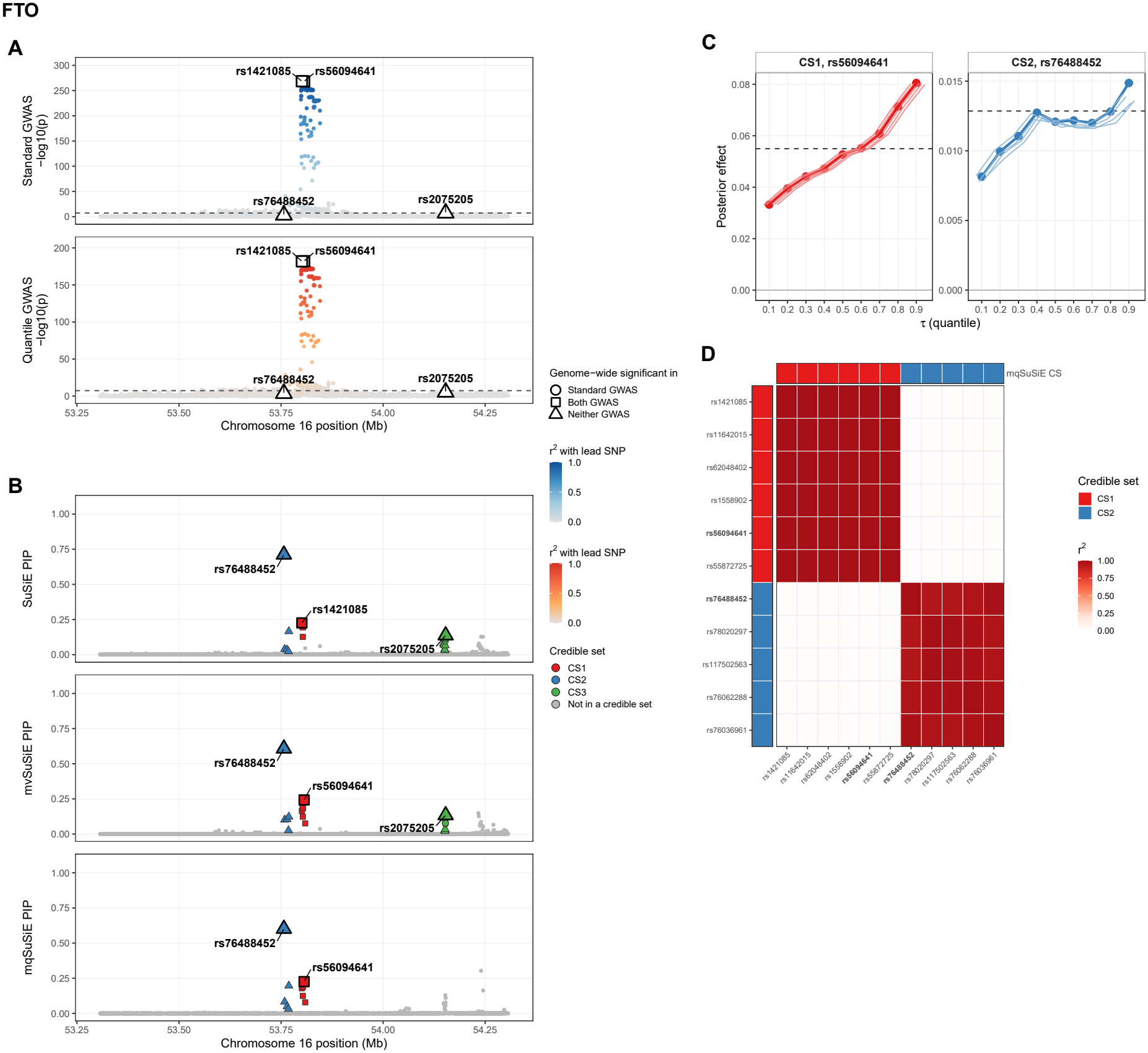
mqSuSiE resolves two *FTO* signals for BMI and shows that the main one acts more strongly in the upper tail.

mqSuSiE reported two 95% credible sets, both also identified by SuSiE and mvSuSiE (Fig. 4B). The first contains six tightly linked SNPs, including both GWAS leads, with no individual PIP above 0.25. The second contains five SNPs and is essentially uncorrelated with the first (Fig. 4D). Both sets are sign confident at all nine quantiles. SuSiE and mvSuSiE each reported an additional downstream set in a region where marginal associations were close to the genome-wide significance threshold in both scans.

The second credible set recovers a secondary *FTO* signal previously reported by Wu et al. (2026), led by rs76488452. In that study, its BMI association strengthened from *P* = 3.6 × 10^−4^ marginally to *P* = 1.8 × 10^−17^ after conditioning on rs1421085, consistent with masking by LD. We observed a similar pattern: the variants in this credible set were below genome-wide significance in both marginal scans, yet all three fine-mapping methods recovered the set with the same lead SNP. The BMI-increasing alleles of rs76488452 and the main-set sentinel rs56094641 were negatively correlated (*r* = −0.15), consistent with partial cancellation of their marginal effects. Thus, even weak LD with a sufficiently strong primary signal can obscure a secondary association, highlighting the value of jointly modeling multiple signals.

mqSuSiE distinguishes the distributional profiles of the two *FTO* signals (Fig. 4C). For the main signal, the posterior mean effect increases from 0.033 at *τ* = 0.1 to 0.081 at *τ* = 0.9, reproducing the upper-tail amplification reported by Wang et al. (2024). Its mean-based SuSiE estimate (≈0.055) obscures this variation. The secondary signal, represented by rs76488452, has smaller effects, ranging from 0.008 to 0.015, with estimates near 0.012 across the middle quantiles and close to its mean-based estimate. This profile is less precisely estimated, so its apparent stability should not be interpreted as evidence of a constant effect. These results suggest that the pronounced upper-tail amplification at this locus is primarily associated with the main rs1421085-containing haplotype, rather than being a property shared by all signals in the region. These profiles were estimated on the SIQReg-transformed BMI scale (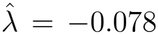, close to logarithmic), selected to reduce scale-induced heterogeneity. The contrast between signals on this common scale provides additional support for signal-specific heterogeneity, although it does not exclude residual scale dependence. This interpretation is consistent with the persistence of the *FTO* variance association on the SIQReg scale reported by Huang et al. (2026).

Overall, mqSuSiE recovers both *FTO* signals identified by genome-wide fine-mapping, including the secondary signal at rs76488452 masked in marginal GWAS, and reports no additional downstream credible set. It also identifies pronounced upper-tail amplification of the main signal on a phenotype scale selected to reduce scale-induced heterogeneity.

### 5.4 Fine-mapping loci for 42 quantitative traits

The *ARHGEF3* and *FTO* examples illustrate effect heterogeneity at individual loci. We next examined how frequently fine-mapped signals show stronger tail effects across the genome and which variants underlie these patterns. Souaiaia et al. (2026) highlighted the disproportionate contribution of rare alleles of large effect to phenotypic extremes, but their evidence, from polygenic scores and sibling trait values, describes the tails in aggregate and does not identify the variants responsible. Our analysis provides a complementary perspective by localizing common and low-frequency signals and characterizing their effects across quantiles. We applied mqSuSiE to 42 UKBB traits spanning lipid, anthropometric, glycaemic, haematological and endocrine biology (the complete list is shown in Table S2).

We address two questions:

- **(Q1)** Mean-based fine-mapping summarizes each signal by a single average effect. How often is there strong posterior evidence that a fine-mapped signal has a larger effect in the lower or upper tail than in the middle of the phenotype distribution?
- **(Q2)** Are credible sets represented by low-frequency variants more likely to be tail enriched than those represented by common variants?

Section 5.4.1 describes the common analysis procedures, and Section 5.4.2 describes the phenotype scales. Sections 5.4.3 and 5.4.4 address (Q1) and (Q2), respectively, across 42 traits. We primarily focus analyses in the main text on 12 representative traits: glycated haemoglobin, glucose, LDL cholesterol, apolipoprotein A, triglycerides, BMI, height, SHBG, insulin-like growth factor 1 (IGF-1), PDW, mean reticulocyte volume and monocyte percentage, with detailed results for the remaining traits given in the Supplementary Material.

#### 5.4.1 Analyses

For each trait, we performed LR and QR GWAS using the samples and variants described in Section 5.1. Both analyses used the SIQReg-transformed phenotype **y**^SIQ^ (Section 3.2) and the same REGENIE step 1 LOCO predictions to adjust for polygenic effects. The LR GWAS used REGENIE step 2, with the corresponding chromosome-specific LOCO prediction as an offset. The QR GWAS used the QRS test implemented in Regenie.QRS (Wang et al., 2025), adjusting first for polygenic effects and then for covariates. For each tested chromosome, we formed **y**^*\**^ using (18) and computed

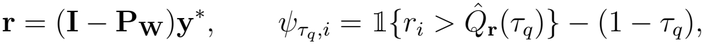

where 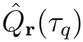 is the empirical *τ*_*q*_ quantile of the residuals. We then computed the QRS statistics *Z*_*jq*_ defined in Section 5.1 at *τ*_*q*_ = 0.1, …, 0.9 and combined the nine quantile-specific *p* values using ACAT (Liu et al., 2019).

SNPs with *p <* 5 × 10^−8^ were considered genome-wide significant. We defined loci separately for LR and QR by iteratively selecting the most significant unassigned SNP, constructing the fine-mapping window specified in Section 5.1, and assigning all significant SNPs within that window to the locus. We then classified loci as LR only (`LR_not_QR`), QR only (`QR_not_LR`), or shared (`LR_and_QR`), according to whether their windows contained significant SNPs from one or both GWAS. QR-only loci therefore represent associations that did not reach genome-wide significance in the mean-based analysis.

Every locus identified by LR or QR was fine-mapped with mqSuSiE, mvSuSiE and SuSiE, using the summary statistics described in Section 5.1 and the settings in Table S1. For the quantile-based methods, a credible set was declared active at *τ*_*q*_ when its average lfsr (15) was below 0.01, and significant when active at one or more quantiles. Each credible set was represented by its top SNP: the member with the largest PIP or, for mqSuSiE, the largest 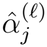 within the single effect *ℓ* defining the set. Overlapping LR and QR locus windows could produce repeated fits of the same region. Within each method, credible sets from different fits sharing the same top SNP were treated as duplicate signals, and only the set with the smallest lfsr was retained.

For each significant mqSuSiE credible set, we retained Gibbs draws in which its single effect was assigned to a member of the set. We applied a common sign to all retained effect profiles, chosen so that the posterior mean effect across the middle quantiles was positive. Within each draw, we averaged the aligned effects over three windows:

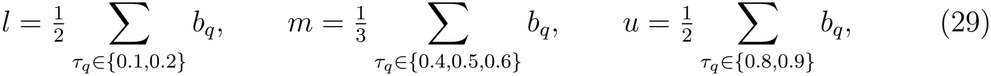

giving a lower-tail, middle and upper-tail effect for each draw. Posterior probabilities were estimated from the retained draws. A set was classified as *upper tail* if only Pr(*u > m*|**Z**) ≥ 0.95 held, *lower tail* if only Pr(*l > m*|**Z**) ≥ 0.95 held, *both tails* if both held, and *flat* otherwise. The first three categories were collectively termed *tail enriched*. As a continuous measure of posterior evidence for tail enrichment, we recorded

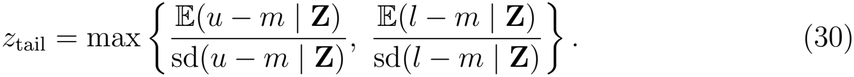

Sets with fewer than 20 retained draws were left unclassified. These comparisons use the joint posterior of the effect trajectory, accounting for dependence across quantiles. This is particularly useful when tail effects are imprecisely estimated because *f*_0_(*τ*) is small: an effect whose sign is uncertain can still be confidently larger in a tail than in the middle.

For (Q1), we estimated the proportion of significant mqSuSiE credible sets classified as tail enriched, overall and separately for each trait, and summarized the contributions of the upper tail, lower tail and both tail classes. We characterized these patterns using the posterior mean tail-to-middle effect ratios and *z*_tail_. To assess whether tail-enriched signals were also recovered by mean-based fine-mapping, we classified an mqSuSiE credible set as *shared* if it contained at least one variant from a SuSiE credible set in the same locus window, and as *mqSuSiE only* otherwise. For (Q2), we compared the MAF of the top SNP across tail classes and examined its relationship with *z*_tail_, which summarizes posterior evidence for a tail effect exceeding the middle effect.

#### 5.4.2 Phenotype scale

Tail enrichment depends on the phenotype scale: a nonlinear transformation can make a constant effect on a latent scale appear stronger in one tail (Huang et al., 2026). Figure S13 shows the distribution of each trait before and after SIQReg transformation.

The effect of the SIQReg transformation varied across traits. For many phenotypes, including creatinine, monocyte percentage and triglycerides, it substantially reduced right skewness and produced approximately symmetric distributions. LDL cholesterol and height were already nearly symmetric and remained so after transformation. For BMI 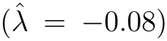, SHBG 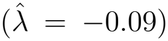 and triglycerides 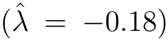, the selected scales were close to logarithmic. Nevertheless, substantial departures from normality remained for some traits: glycated haemoglobin and lymphocyte count retained right skewness, neutrophil percentage was left skewed, glucose remained sharply peaked with long tails, and PDW retained its discrete structure.

Tail enrichment was therefore evaluated on trait-specific scales selected to reduce heterogeneity in covariate effects across quantiles. This choice, together with the reduction in skewness for many traits, makes the original measurement scale a less compelling explanation for observed tail amplification. However, residual scale-induced heterogeneity cannot be excluded.

#### 5.4.3 Prevalence and patterns of tail-enriched effects (Q1)

We assessed how often fine-mapped signals showed strong posterior evidence of a larger effect in a tail than in the middle of the phenotype distribution. Overall, 12% of significant mqSuSiE credible sets pooled across the 42 traits were tail enriched, with trait-specific proportions ranging from near zero to approximately 40% (Figure 5). Several lipid and glycaemic traits had particularly high proportions, including cholesterol, LDL cholesterol, glycated haemoglobin and glucose. Blood-cell traits also varied substantially, with higher proportions for neutrophil and eosinophil percentages, PDW and mean reticulocyte volume than for several cell counts. Among physical measures, tail enrichment was more frequent for BMI, waist circumference and weight than for height and sitting height. Thus, detectable tail amplification was widespread, but its frequency differed both across and within broad phenotype categories.

**Figure 5:**
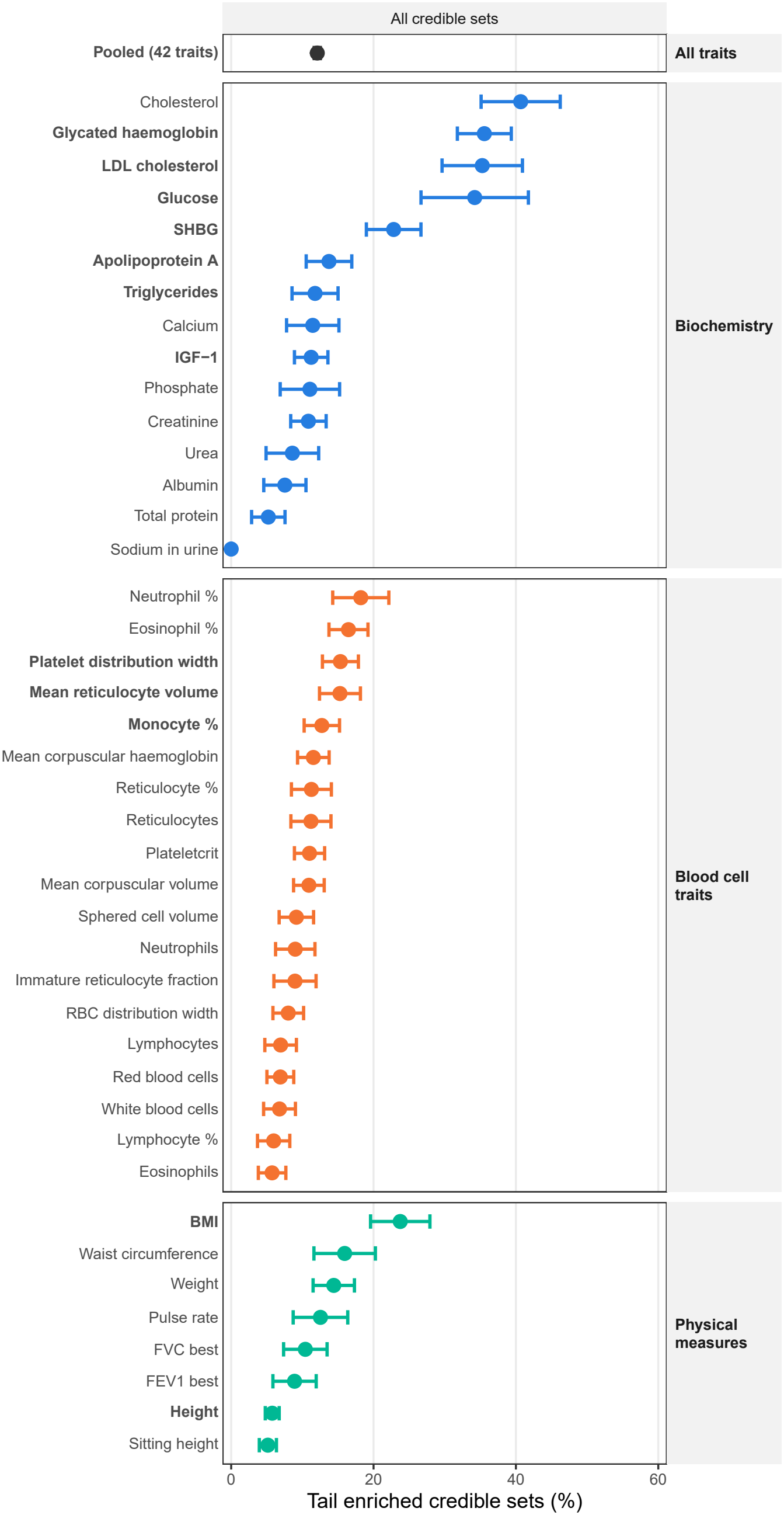
Percentage of tail-enriched mqSuSiE credible sets per UKBB trait. Rows are traits, grouped by type (right strips; colour) and ordered within each group by percentage; bold, the 12 traits of Figs. 6 and 7. A significant credible set is tail enriched when Pr(*u > m* | **Z**) ≥ 0.95 or Pr(*l > m* | **Z**) ≥ 0.95. The top row (All traits) pools the significant credible sets of all 42 traits. Points, percentage of credible sets that are tail enriched; bars, 95% Wald confidence intervals.

Figure 6 shows the estimated magnitude and direction of these differences for twelve representative traits (complete results for 42 traits are shown in the Supplementary Material). Each credible set is positioned by its lower-tail and upper-tail effects relative to its middle effect, on the log_2_ scale. The origin corresponds to equal effects across the three windows. Point positions show the estimated tail-to-middle effect ratios, whereas triangles identify tail-enriched sets supported by a posterior probability of at least 0.95. Figure 7 complements these ratios with *z*_tail_, which measures posterior evidence for a tail-middle difference.

**Figure 6:**
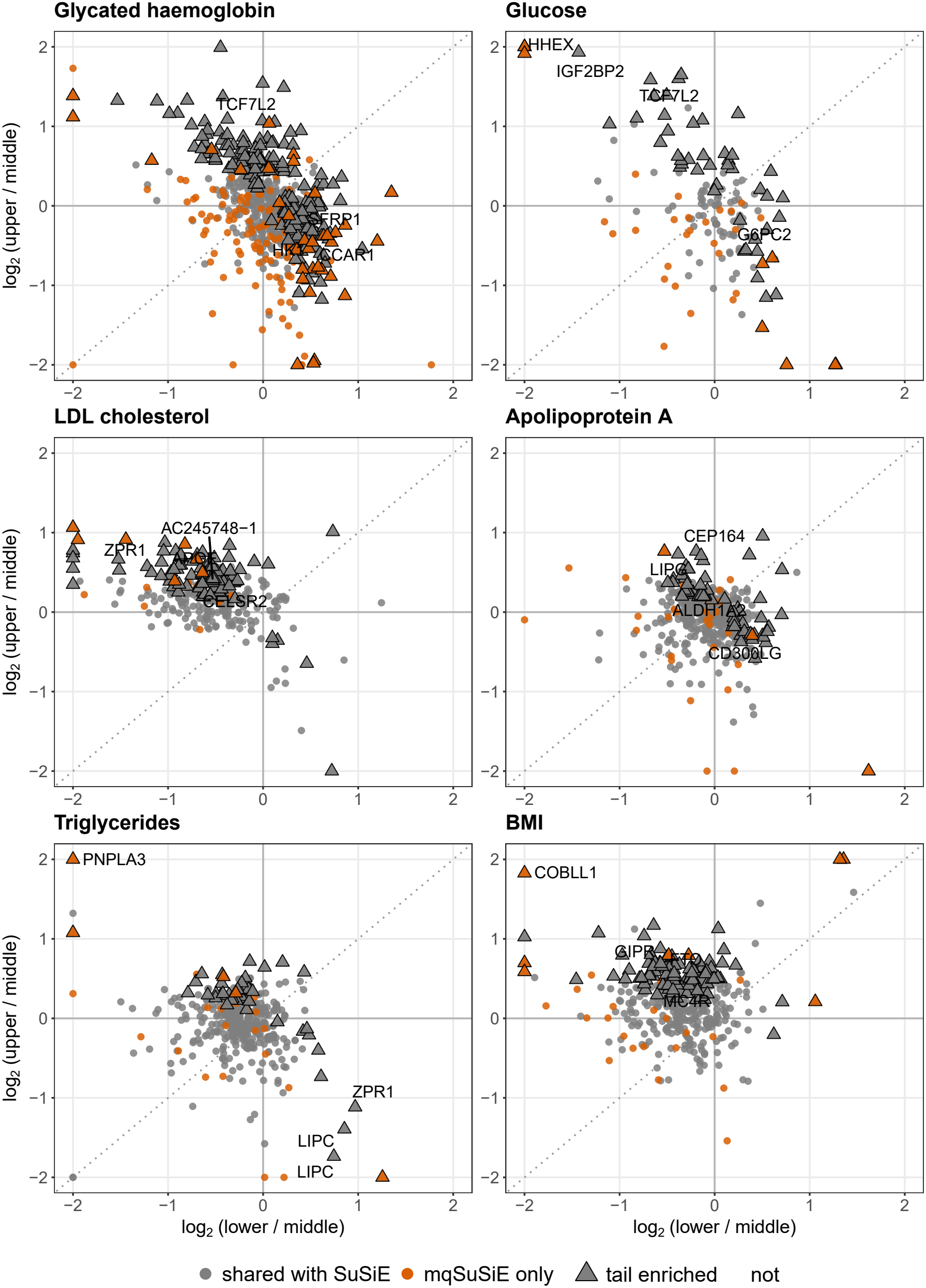
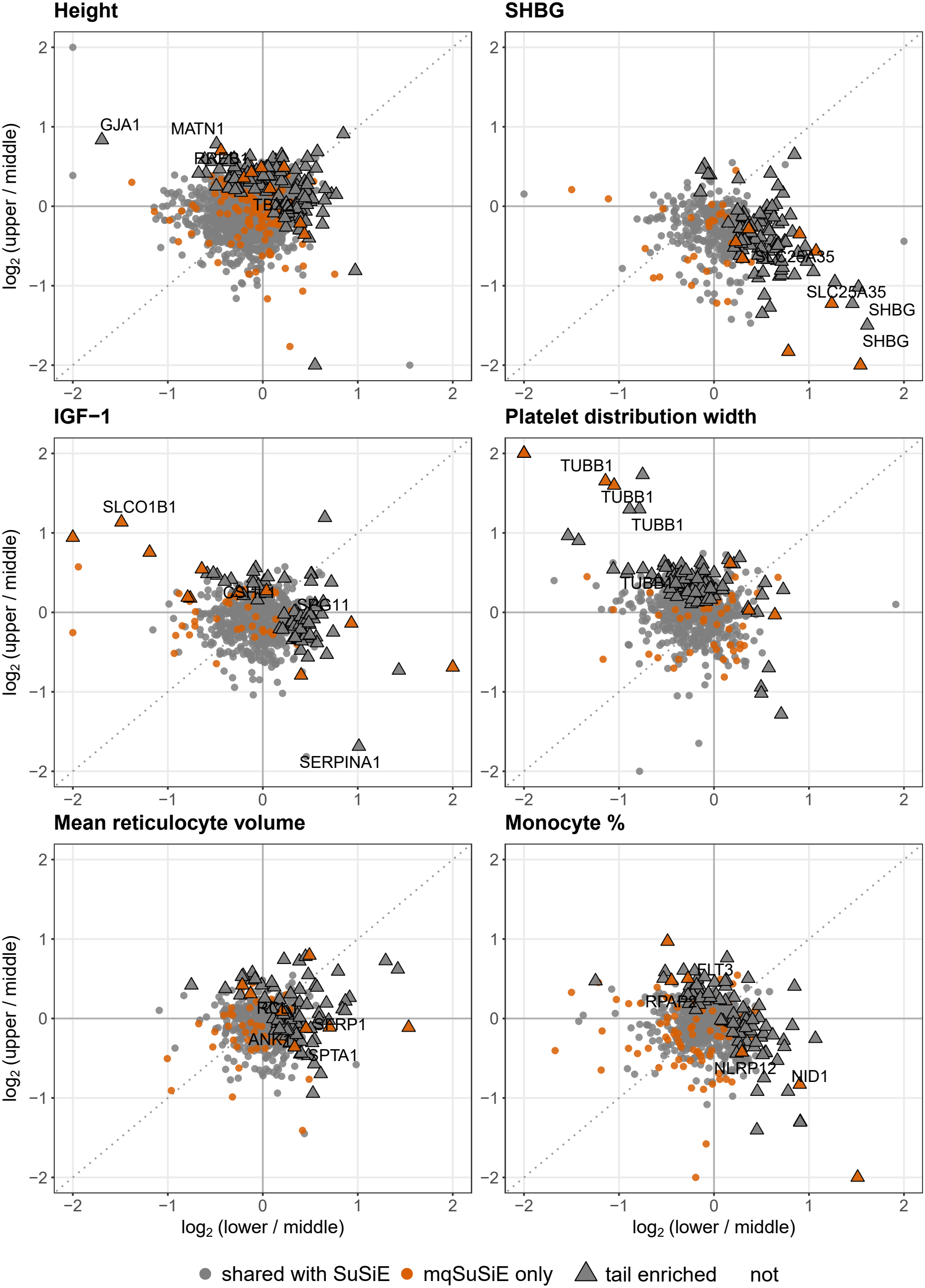
Tail versus middle effects of fine-mapped signals for 12 UKBB traits. Panels, left to right and top to bottom: glycated haemoglobin, glucose, LDL cholesterol (direct), apolipoprotein A, triglycerides, BMI, height, sex hormone-binding globulin (SHBG), insulin-like growth factor 1, platelet distribution width, mean reticulocyte volume and monocyte percentage; each panel is titled with its trait. Each point is a significant mqSuSiE credible set, placed by the posterior mean of its lower tail effect (*τ* = 0.1, 0.2; horizontal axis) and upper tail effect (*τ* = 0.8, 0.9; vertical axis), each divided by its middle effect (*τ* = 0.4, 0.5, 0.6) and shown on the log_2_ scale, after the effect profile is sign aligned so that the middle effect is positive. Solid grey lines at 0 mark a tail effect equal to the middle effect, so the origin corresponds to a pure location shift; the dotted diagonal marks equal ratios in the two tails. Points above the horizontal line act more strongly in the upper tail, and points to the left of the vertical line act more weakly in the lower tail. Triangles, tail enriched credible sets (Pr(*u > m* | **Z**) ≥ 0.95 or Pr(*l > m* | **Z**) ≥ 0.95); circles, other credible sets. Grey, credible sets sharing at least one variant with a SuSiE (mean) credible set in the same window; orange, credible sets found by mqSuSiE only. The four credible sets with the largest |*z*_tail_| in each panel are labelled by the gene that names their fine-mapping window. log_2_ ratios are truncated to [−2, 2]; ratios below 1*/*4, and tail effects of opposite sign to the middle effect, are plotted at −2.

**Figure 7:**
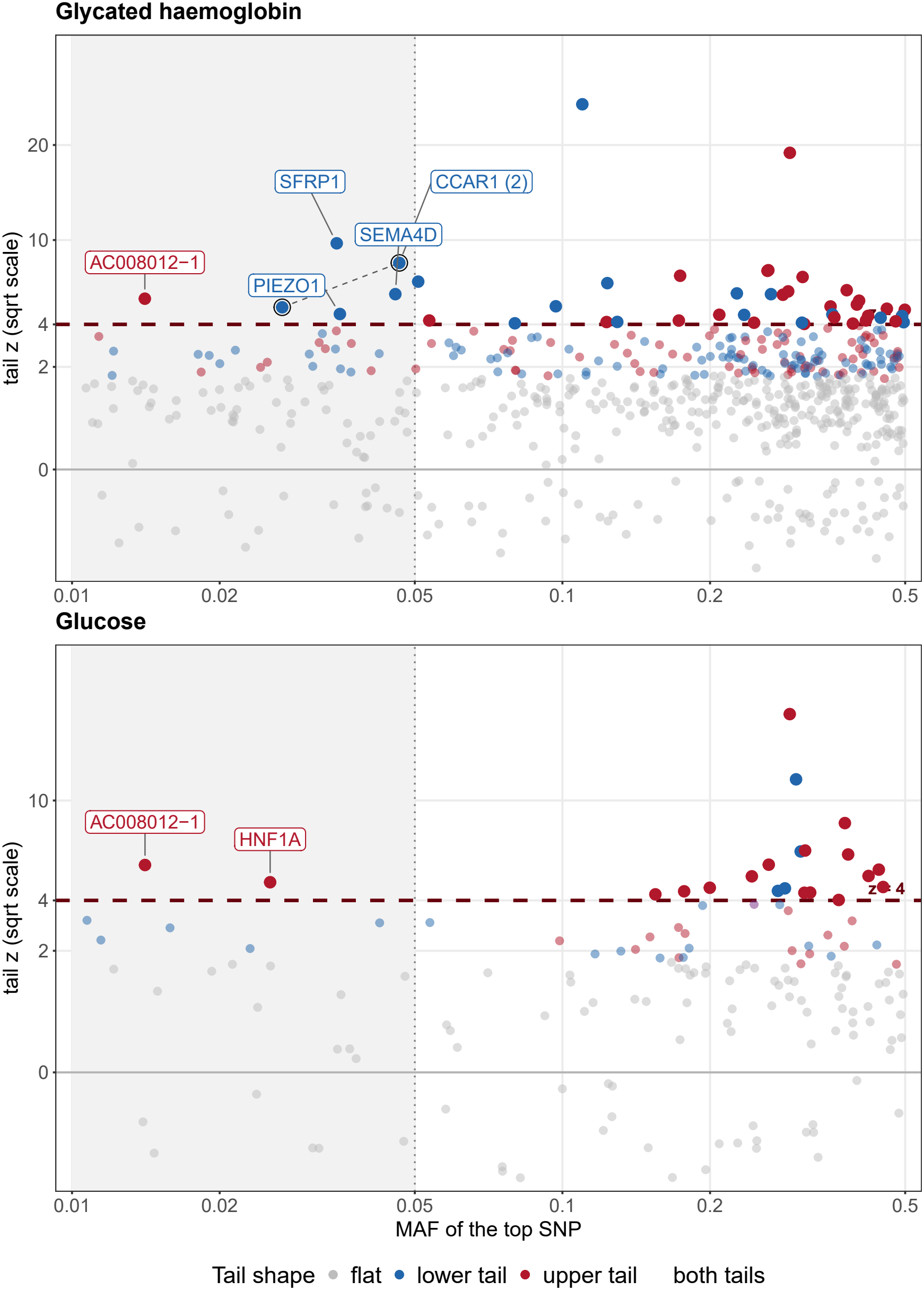
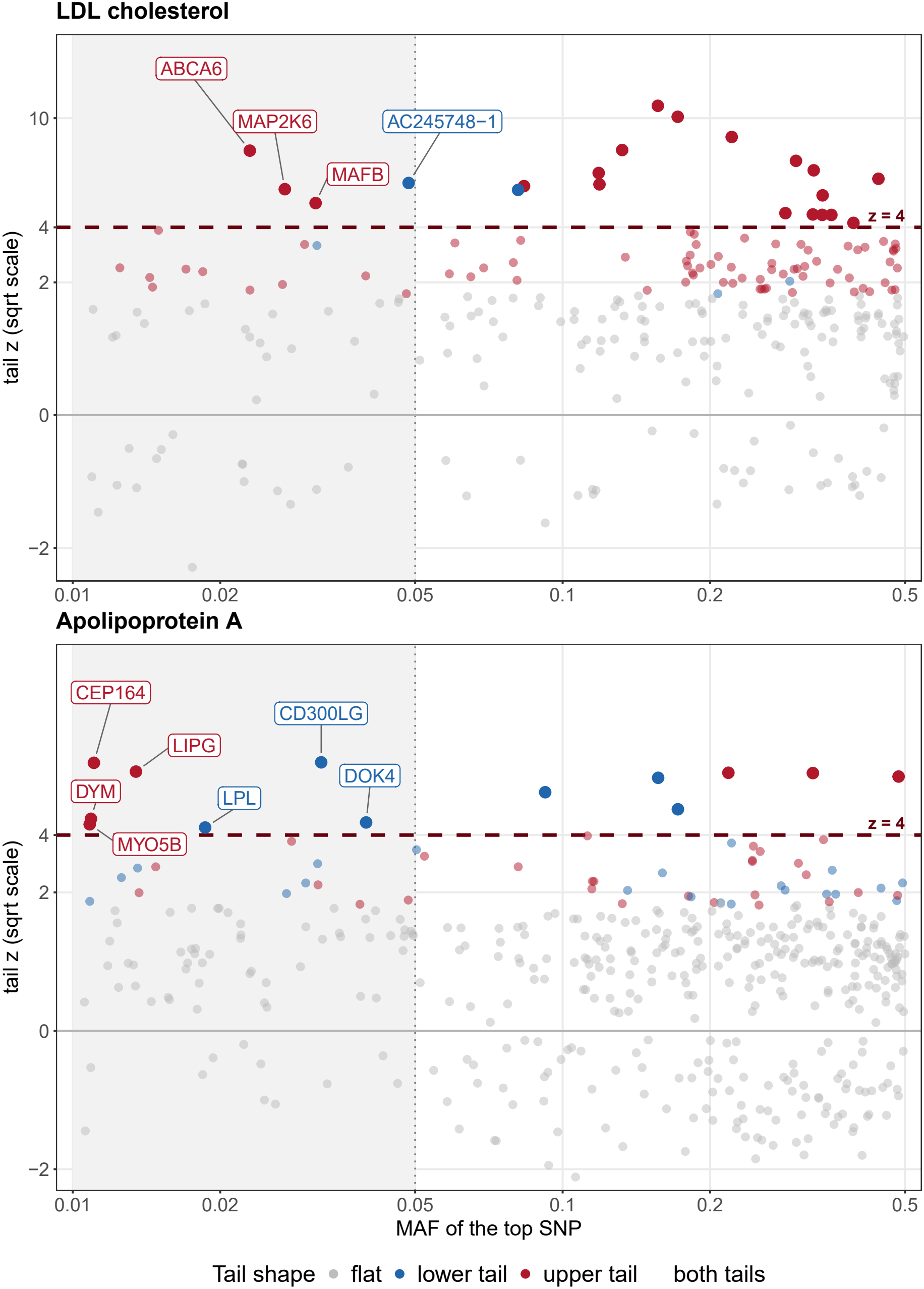
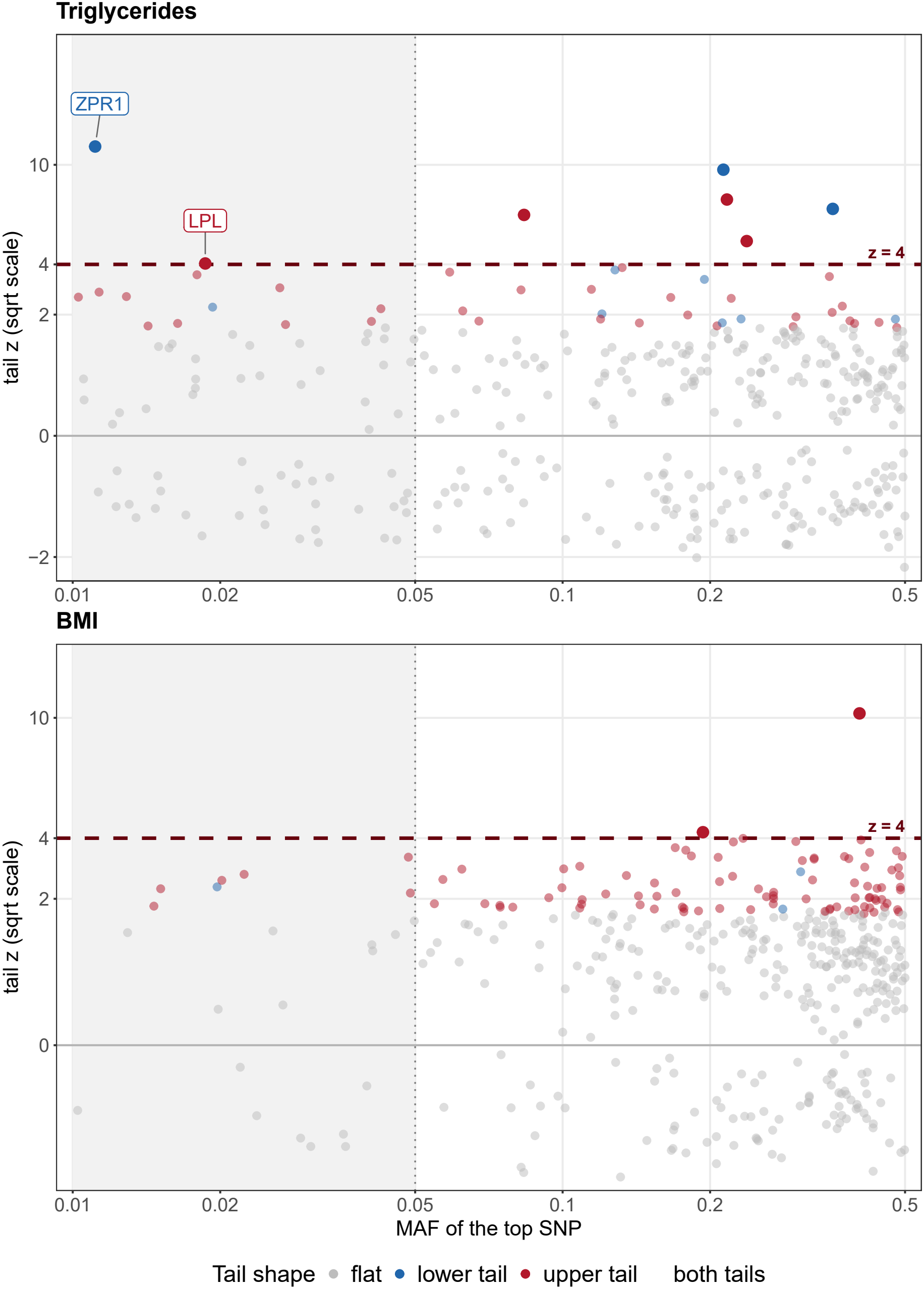
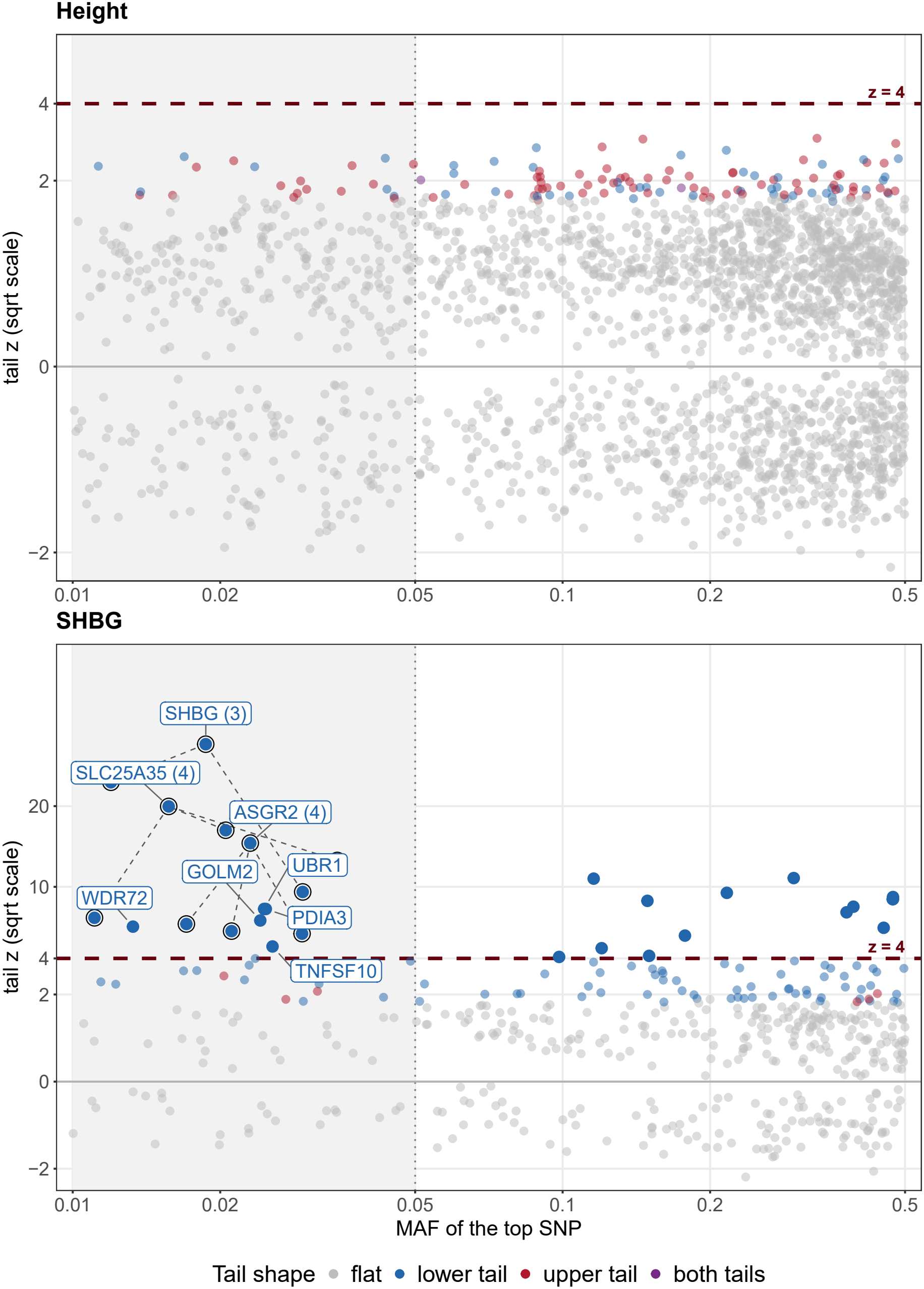
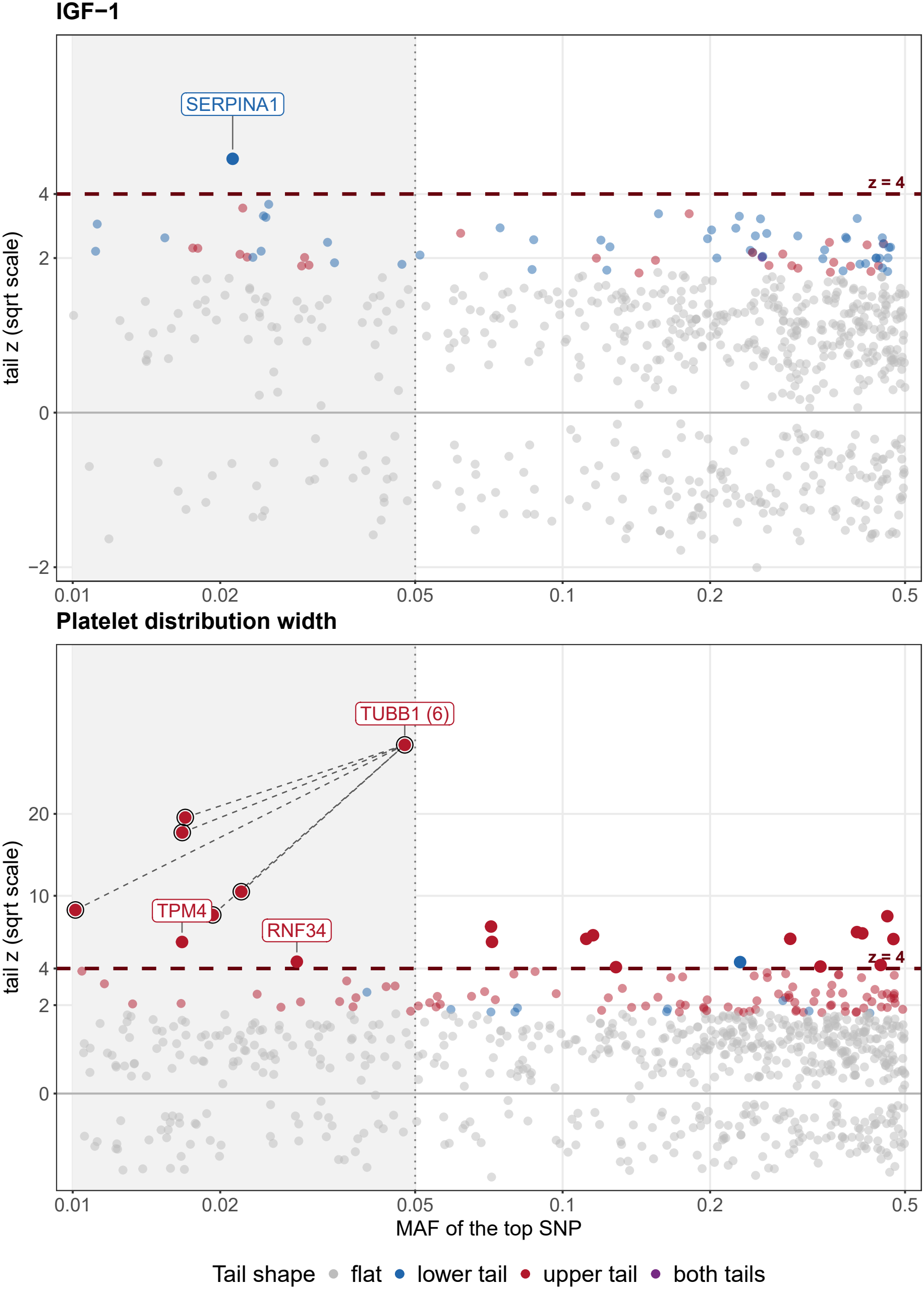
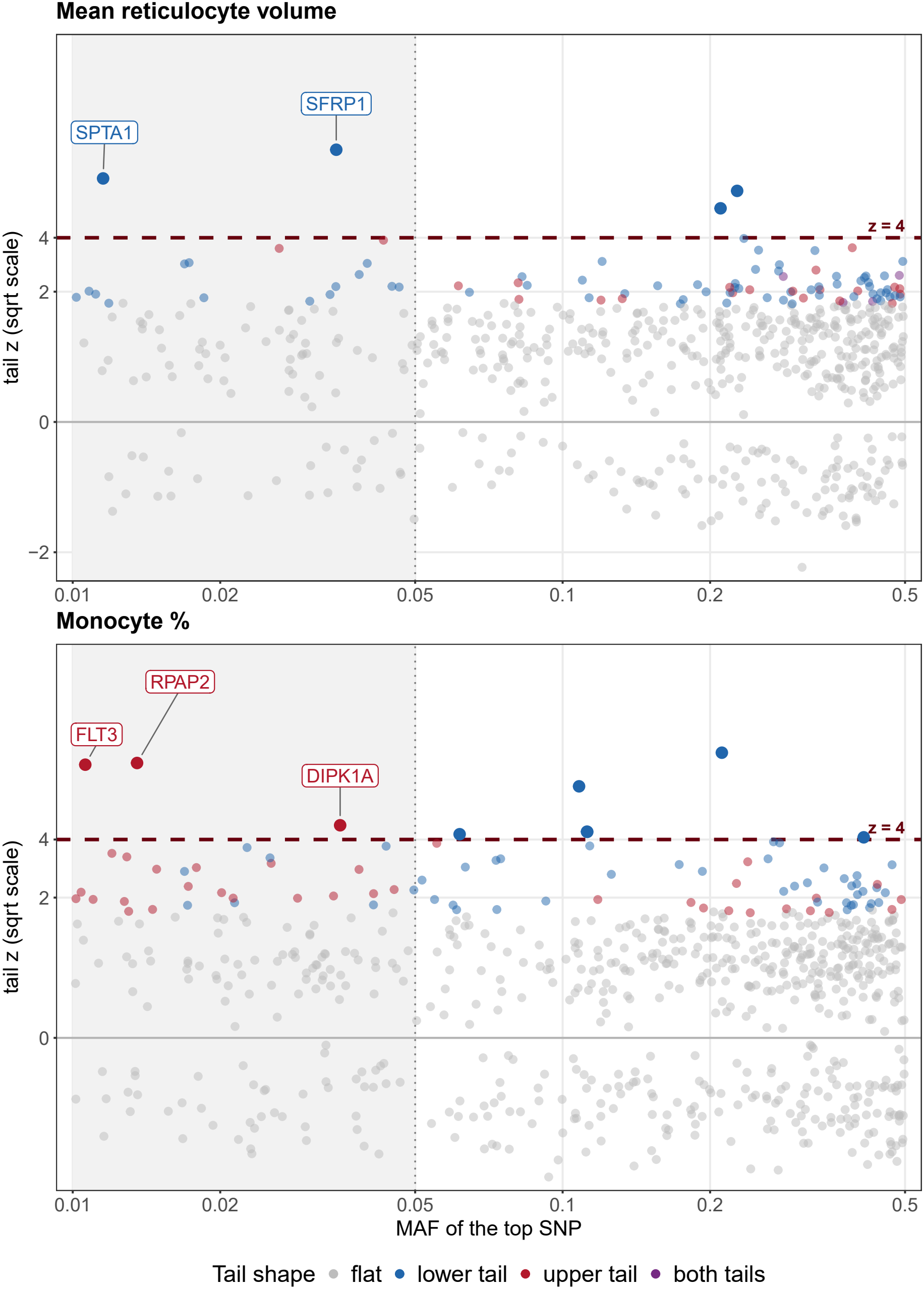
Tail excess against allele frequency of the mqSuSiE credible sets for 12 UKBB traits. Panels as in Fig. 6, one per row. Each point is a significant mqSuSiE credible set kept after duplicate removal, summarised by its top SNP, the member with the largest PIP. The horizontal axis is the MAF of the top SNP on a log scale, from 0.01 (the fine-mapping MAF filter) to 0.5; every credible set is shown, and the shaded region, MAF ≤ 0.05, is the range in which credible sets are labelled. The vertical axis is *z*_tail_ (30), the larger of the posterior *z* scores of the upper tail minus middle and lower tail minus middle effects, on a signed square root scale; positive values mean that a tail effect exceeds the middle effect, and the solid grey line marks *z*_tail_ = 0. Colour, tail class: grey, flat; blue, lower tail; red, upper tail; purple, both tails. The dark red dashed line marks *z*_tail_ = 4; credible sets at or above it are drawn larger, and those below it smaller and paler. Credible sets at or above the line whose top SNP has MAF ≤ 0.05 are labelled by the gene that names their fine-mapping window; those with a more common top SNP are drawn but not labelled. A label GENE (*k*) marks the labelled set with the largest *z*_tail_ among *k* such sets from one window; the other *k* − 1 sets are ringed in black and joined to it by dashed lines. Tail windows: lower *τ* = 0.1, 0.2, middle *τ* = 0.4, 0.5, 0.6, upper *τ* = 0.8, 0.9.

The direction of tail enrichment differed substantially across traits. LDL cholesterol, BMI and PDW showed a predominance of upper-tail amplification: many signals had larger effects in the upper tail and smaller effects in the lower tail than in the middle. Examples included signals at the *APOE* and *CELSR2* loci for LDL cholesterol, *FTO* for BMI, and *TUBB1* for PDW. The *FTO* signal had an upper-tail effect approximately 1.47 times its middle effect, whereas the *TUBB1* signals showed particularly pronounced amplification, with upper-tail effects approximately 1.5 to 3.3 times their middle effects. SHBG showed the opposite pattern, with predominantly lower-tail enrichment and some of the strongest posterior evidence concentrated around the *SHBG* region.

Other traits showed contrasting profiles across loci rather than a single predominant direction. For glucose, *TCF7L2, HHEX* and *IGF2BP2* showed upper-tail amplification, whereas *G6PC2* showed lower-tail amplification. Glycated haemoglobin likewise included an upper-tail signal at *TCF7L2* and lower-tail signals at loci labelled *HK1, SFRP1* and *CCAR1*. Opposing profiles were also evident for apolipoprotein A and triglycerides. For triglycerides, the *ZPR1* and *LIPC* signals were stronger in the lower tail, whereas the *PNPLA3* signal was stronger in the upper tail.

For several traits, pronounced heterogeneity was concentrated at a small number of loci. Examples included lower-tail enrichment at *SERPINA1* for IGF-1 and at *SPTA1* and *SFRP1* for mean reticulocyte volume. Monocyte percentage included upper-tail signals at *FLT3* and *RPAP2* and a lower-tail signal at *LYZ*. In contrast, height showed comparatively modest posterior evidence for tail amplification, with no credible set reaching *z*_tail_ ≥ 4, despite some large estimated tail-middle ratios.

Many tail-enriched credible sets overlapped sets identified by mean-based SuSiE (grey triangles in Figure 6). Thus, detection by mean-based fine-mapping does not imply that a signal has a constant effect across the distribution: mqSuSiE adds information about variation that a single average effect cannot describe.

Two observations suggest that these patterns are not simply consequences of phenotype skewness or lower precision in the tails. First, tail enrichment requires the tail effect to exceed the middle effect with posterior probability at least 0.95, accounting for uncertainty and dependence between the estimates. For a given estimated contrast, greater uncertainty generally makes this criterion harder to meet. Second, the direction of enrichment differed across traits with approximately symmetric transformed distributions: tail-enriched sets were predominantly upper tail for LDL cholesterol (92 of 97) and BMI (92 of 95), but lower tail for SHBG (99 of 105). These contrasting patterns indicate that the direction of tail amplification is not determined by marginal phenotype shape alone, although residual scale dependence cannot be excluded.

#### 5.4.4 Allele frequency of tail-enriched signals (Q2)

We compared credible sets represented by low-frequency top SNPs (0.01 ≤ MAF *<* 0.05) with those represented by common top SNPs (MAF ≥ 0.05). Pooling credible sets across the 42 traits, tail enrichment was significantly more frequent among low-frequency sets (odds ratio 1.2; two-sided Fisher exact test *p* = 9.4 × 10^−4^). Trait-specific associations varied; for SHBG, 40% of low-frequency sets were tail enriched, compared with 19% of common sets (odds ratio 2.8, *p* = 1.6 × 10^−4^). Figure 7 shows how posterior evidence for tail enrichment, measured by *z*_tail_, varies with allele frequency.

Signals with strong posterior evidence of tail enrichment occurred across the allele-frequency spectrum. Common variant examples included *FTO* for BMI, *TCF7L2* and *G6PC2* for glucose, and the *APOE* region for LDL cholesterol. However, several traits also showed well-supported low-frequency signals at biologically relevant loci. These examples differed in both the affected trait and the tail in which the effect was amplified.

For PDW, the strongest evidence was concentrated at *TUBB1*. Multiple reported credible sets had distinct top SNPs with MAF below 0.05 and *z*_tail_ *>* 10. A further upper-tail set mapped to *TPM4* (top SNP MAF 0.017, *z*_tail_ = 5.9). Both genes have established roles in platelet formation and structure: pathogenic *TUBB1* variants cause macrothrombocytopenia and platelet anisocytosis, whereas truncating *TPM4* variants disrupt platelet production and cause dominant macrothrombocytopenia (Kunishima et al., 2009; Palma-Barqueros et al., 2021; Pleines et al., 2017).

SHBG showed the clearest concentration of strong tail effects at low frequency. Of its 26 credible sets with *z*_tail_ ≥ 5, 15 have a top SNP with MAF below 0.05 (58%, against 17% of all SHBG credible sets; odds ratio 8.1, *p* = 1.1 × 10^−6^), as do six of the eight with *z*_tail_ *>* 10. Several of the strongest mapped to the chromosome 17 region containing *SHBG*, including sets from windows labelled *SHBG, SLC25A35* and *ASGR2*. The region is known to harbour coding variants that alter circulating SHBG concentrations and protein function (Hogeveen et al., 2002). The concentration of posterior evidence in this region therefore connects the lower-tail profiles to an established determinant of the measured protein, although the functions of our top variants remain unresolved.

The additional haematological traits provided further examples. Mean reticulocyte volume showed lower-tail enrichment at *SPTA1*, which encodes a component of the erythrocyte membrane skeleton. Rare loss-of-function variants in *SPTA1* have been associated with reduced reticulocyte volume and increased reticulocyte percentage, directly linking the gene to the measured phenotype (Sorokin et al., 2022). Monocyte percentage showed an upper-tail signal at *FLT3*. At this gene, the established low-frequency variant rs76428106 is associated with increased monocyte count; functional studies showed that it creates a cryptic splice site and increases circulating FLT3 ligand (Jain et al., 2017; Saevarsdottir et al., 2020). These findings support the biological relevance of the loci, while the quantile profiles identify distributional features not established by those earlier studies.

For glycated haemoglobin, several low-frequency signals showed strong posterior evidence of lower-tail enrichment, including loci labelled *SFRP1, CCAR1* and *PIEZO1*. The *PIEZO1* signal has a particularly clear biological context: variation in this erythrocyte ion-channel gene can alter glycated haemoglobin through red-cell lifespan, independently of corresponding changes in glycaemia (Jacobs et al., 2024). For glucose, an upper-tail signal mapped to *HNF1A*, where functional coding variants impair transcriptional activity and increase diabetes risk (Najmi et al., 2017). Thus, tail-enriched signals for these related biomarkers can map to genes involved in either glucose regulation or erythrocyte biology.

Other supported examples included the upper-tail LDL cholesterol signal at *ABCA6*, represented by the missense variant rs77542162 (p.Cys1359Arg; MAF 0.023, *z*_tail_ = 7.9), extending the established LDL association of this variant (van Leeuwen et al., 2015). Triglycerides showed a low-frequency lower-tail signal at the *ZPR1/APOA5* locus (rs186808413, MAF 0.011, *z*_tail_ = 11.4). IGF-1 also showed lower-tail enrichment at *SERPINA1*, where the low-frequency Z allele has previously been associated with reduced circulating IGF-1 (Fawcett et al., 2021).

Overall, tail enrichment was modestly but significantly more frequent among credible sets represented by low-frequency than common SNPs. Several low-frequency signals with strong posterior evidence of tail amplification mapped to loci with established relevance to the corresponding traits. Quantile fine-mapping localizes these signals and characterizes their tail-middle differences, while the biological interpretation of individual variants requires additional functional evidence. These results complement Souaiaia et al. (2026) by resolving distributional effect profiles at individual common and low-frequency signals.

## 6 Discussion

We developed mqSuSiE to identify genetic signals jointly across phenotype quantiles and characterize how their effects vary along the distribution. The method combines a smoothness prior on effect trajectories with an analytically derived covariance structure for quantile regression summary statistics. It shares information across neighboring quantiles while accounting for sampling dependence and differences in precision across quantile levels, allowing effect trajectories to be estimated with appropriate uncertainty. In simulations, mqSuSiE was well calibrated and more powerful than mean-based SuSiE and multivariate fine-mapping with mvSuSiE, with the largest gains when effects were stronger in the tails and phenotype distributions were skewed. These results support the value of incorporating the structure of quantile-specific associations into fine-mapping.

The main empirical finding is that tail amplification is a recurring, trait-dependent feature of fine-mapped genetic signals. Across 42 UK Biobank traits spanning blood biochemistry, blood cell traits and physical measures, 12% of significant credible sets were tail enriched, with trait-specific proportions ranging from near zero to approximately 40%. Several lipid and glycaemic traits showed high proportions, whereas height-related measures showed substantially lower proportions. The predominant direction of enrichment also differed across traits. Together, these findings reveal variation in genetic effects that cannot be captured from average effects alone and motivate characterizing associations across the phenotype distribution, particularly when unusually high or low values are of biological or clinical interest.

Most of this information complemented signals already identified by mean-based fine-mapping: only 8.4% (1,870 of 22,196) of significant mqSuSiE credible sets were not shared with SuSiE. The contribution of quantile fine-mapping therefore extends beyond the discovery of additional associations. It distinguishes signals with relatively constant effects from those with tail amplification or opposing effects across quantiles, even when their mean associations are similar. For signals whose effects change sign, cancellation can also make the mean association weak or undetectable. Joint inference across quantiles provides a framework for identifying such signals while localizing their underlying putative causal variants.

Tail enrichment was modestly but significantly more frequent among credible sets represented by low-frequency than common top SNPs in the pooled analysis across 42 traits (odds ratio 1.2, *p* = 9.4×10^−4^), although the association varied greatly across traits.

Several pronounced examples of tail amplification involved low-frequency signals at loci with established relevance to the corresponding phenotype. These findings complement previous reports that rare variants of large effect may contribute disproportionately to phenotypic extremes (Souaiaia et al., 2026), by identifying individual fine-mapped signals and characterizing their effects across quantiles. Because our analysis excluded variants with MAF *<* 0.01, whether tail enrichment is more pronounced among rarer variants remains an open question.

Quantile-dependent effects provide candidates for investigating the mechanisms underlying genetic heterogeneity. The higher frequency of tail enrichment for several lipid and glycaemic traits, and for BMI relative to height, may reflect differences in how genetic effects depend on physiological context. Effects on circulating metabolic markers could be modified by diet, adiposity, insulin sensitivity or hormonal state, producing amplification under particular metabolic conditions. This interpretation is consistent with reported gene-environment interactions for cardiometabolic biomarkers and a greater relative contribution of such interactions to BMI than to height (Westerman et al., 2022). In our analyses, upper-tail amplification at *FTO* for BMI and *TCF7L2* for glucose provides specific candidates for investigating such modification. Adult height, by contrast, integrates growth over development and may be less responsive to current physiological conditions. The contrasting upper-tail effects at *TCF7L2* and lower-tail effects at *G6PC2* also suggest that different loci can generate distinct distributional profiles within the same trait. Follow-up functional studies and analyses incorporating measured environmental, physiological or genetic modifiers are needed to distinguish mechanisms.

Phenotype scale is central to interpreting these results. Nonlinear transformations can induce quantile-dependent associations even when effects are constant on an underlying scale (Huang et al., 2026). We therefore applied all methods to the same trait-specific SIQReg-transformed phenotype, reducing a major source of scale-induced heterogeneity and ensuring consistent comparisons. Persistence after this transformation strengthens the motivation to investigate the remaining heterogeneity, but does not establish that it is independent of scale.

The benefits of mqSuSiE’s structured modeling depend on its assumptions and come with corresponding tradeoffs. Sharing information across neighboring quantiles can improve inference when effect trajectories vary gradually, but may reduce sensitivity to abrupt or highly localized effects and extend posterior support to neighboring quantiles where the true effect is zero. Differences between mqSuSiE and mvSuSiE also reflect effect scaling and treatment of sampling dependence, in addition to prior specification. Supplying mvSuSiE with the analytically derived cross-quantile correlation improved its performance in simulations, indicating that accounting for this dependence contributes to the gains.

In summary, mqSuSiE connects variant localization with the characterization of genetic effects across the phenotype distribution. The results show how fine-mapping can move beyond identifying which variants influence a trait to describing how their associations differ between its middle and tails, providing more focused hypotheses about the genetic contributions to phenotypic extremes.

## Acknowledgements

This research has been partially supported by NIH grant MH140223. This research has been conducted using the UK Biobank Resource under Application Number 41849. We thank Atlas Khan for help with the UKBB data processing. We also thank Zhenhong Huang for many insightful discussions.

## Data Availability

The individual-level genotype and phenotype data are available to approved researchers through the UK Biobank web portal at https://www.ukbiobank.ac.uk/.

## Code Availability

Source code for the mqSuSiE package is available at https://github.com/daoyuan-lai/mqSuSiE.

